# Vascular Leakage Contributes to Secondary Cone Degeneration in a Mouse Model of Retinitis Pigmentosa

**DOI:** 10.64898/2026.12.10.773128

**Authors:** Joseph Bunker, Sarah Farid, Shabnam Majidi, Ryoji Amamoto

## Abstract

Retinitis pigmentosa (RP), a leading cause of hereditary blindness, is a genetically heterogeneous retinal degenerative disease characterized by primary rod photoreceptor loss followed by secondary cone photoreceptor loss. Because cones mediate high-acuity daytime vision, this secondary cone degeneration accounts for the most severe vision loss and impairment experienced by patients. However, the mechanisms underlying secondary cone degeneration remain incompletely understood. Although vascular remodeling and blood-retinal barrier (BRB) dysfunction are common features of RP, whether vascular leakage contributes to secondary cone degeneration remains unclear. Here, we investigated the causal relationship between vascular leakage and cone degeneration in the rd1 mouse model of RP. We found that vascular leakage was temporally and spatially associated with secondary cone degeneration, with extravasated blood-derived molecules directly impinging upon surviving cones following rod loss. Pharmacological inhibition of VEGF signaling with Aflibercept significantly reduced vascular leakage and preserved cones, even when administered after the onset of leakage and cone degeneration. To independently corroborate the causal contribution of vascular leakage to cone degeneration, we leveraged Retinoic Acid (RA) signaling as a genetic approach to modulate cone survival. Exogenous activation of RA signaling in Muller glia, which protects nearby cones from degeneration, induced local vascular pruning and reduced leakage. Conversely, genetic ablation of endogenous RA signaling, which exacerbates cone degeneration, increased vascular density and leakage in the dorsal retina. Importantly, genetically inducing vascular leakage either through Vegfa overexpression or Norrin (Ndp) knockout attenuated RA-mediated cone survival, demonstrating that the cone-protective effects of RA signaling depend, at least in part, on reducing vascular leakage. Notably, ectopic induction of vascular leakage was insufficient to induce cone degeneration in wild-type retinas in which rods are present, suggesting that primary rod degeneration sensitizes cones to the detrimental effects of leakage. Together, these findings establish vascular leakage as a causal contributor to secondary cone degeneration and identify vascular dysfunction as a potential therapeutic target for preserving cones in RP.

## INTRODUCTION

Retinitis Pigmentosa (RP) is a leading cause of inherited blindness, affecting approximately 1 in 4,000 people worldwide^1^. RP comprises a genetically heterogeneous group of retinal degenerative disorders characterized by the initial degeneration of rod photoreceptors, followed by secondary degeneration of cone photoreceptors. As a result of rod loss, patients typically experience night blindness by adolescence^1^. Subsequent cone degeneration results in loss of high-acuity daytime vision first in the mid-periphery, resulting in tunnel vision typically by early adulthood and often progressing to central vision loss^1^. Although gene augmentation therapies offer promise for inherited retinal disease, such as RPE65 mutation-associated retinal dystrophy^2–5^, the genetic diversity of RP presents a major challenge to developing broadly applicable gene therapies. Currently, 103 genes have been associated with RP^6^, and additional disease-causing genes remain unidentified^7^. Importantly, many RP-associated mutations affect rod-specific genes, yet cone degeneration occurs secondarily, even when cones do not express the RP-associated gene^8^. Thus, despite the genetic heterogeneity of RP, secondary cone degeneration represents a shared, non-cell-autonomous component of disease progression. Because cone loss is responsible for the loss of high-acuity daytime vision, accounting for the most debilitating effects of the disease, identifying strategies that preserve cones independently of the causal RP mutation is an attractive gene-agnostic therapeutic approach. However, the mechanisms driving secondary cone degeneration remain incompletely understood.

Several mechanisms have been proposed to contribute to secondary cone degeneration in RP, including the loss of rod-derived trophic factors, metabolic insufficiency, oxidative stress, and neuroinflammation^9–29^. The diversity of these proposed mechanisms suggests that secondary cone degeneration may reflect more than the simple loss of neighboring rod photoreceptors, but rather a broader disruption of the retinal microenvironment. Supporting a role for the local environment in determining cone susceptibility to degeneration, cones in the peripheral retina have been shown to survive long-term despite extensive rod loss in multiple mouse models of RP^30–40^. We have recently demonstrated that this regional resilience is mediated by Retinoic Acid (RA) signaling in neighboring Muller glia^41^, highlighting the importance of local, non-cell-autonomous signals in determining cone death and survival following rod degeneration. The loss of rods, which account for approximately 95% of cells in the Outer Nuclear Layer (ONL) in both the human and mouse retina^42,43^, results in substantial remodeling of retinal architecture and cellular interactions^44,45^. Such remodeling has the potential to disrupt the interactions between cones and the surrounding Muller glia, RPE, and retinal vasculature, all of which contribute to maintaining photoreceptor homeostasis^46–48^. Thus, alterations in the broader retinal microenvironment may represent an important, yet incompletely understood, contributor to secondary cone degeneration.

Previous studies have established that retinal vascular remodeling and dysfunction are common features of RP in both mouse models and human patients. The retinal vasculature is organized into three capillary plexuses: the superficial vascular plexus, located adjacent to the retinal ganglion cell layer; the intermediate vascular plexus, located at the interface between the inner plexiform and inner nuclear layers; and the deep vascular plexus, located adjacent to the outer plexiform layer, closest to the photoreceptors^49,50^. The inner blood-retinal barrier (BRB) strictly limits both the transcellular and paracellular transport of blood-derived components from these vascular plexuses into the retinal parenchyma^47^. Peripheral retinal vascular loss has been reported in patients with RP^51^. Similarly, in genetically distinct mouse models of RP, including rd10, rd1, and Rho^-/-^, blood vessel density is decreased, especially in the intermediate and deep vascular plexuses, and is accompanied by a decrease in retinal perfusion^52–54^. These findings suggest that pruning of the retinal vasculature is a conserved feature of RP. Dysfunction of the BRB has also been reported in RP. Cystoid macular edema (CME), a common complication of RP characterized by fluid accumulation in the macula, occurs in approximately 10 – 50% of patients^55,56^. Importantly, evidence of BRB dysfunction has also been reported in patients with RP in the absence of CME, including extravascular albumin in postmortem retinal tissue^57^ and aberrant fluorescein accumulation and leakage based on fluorescein angiography in living patients with genetically distinct forms of RP^53,58^. Likewise, in the rd10 mouse model of RP, leakage of the endogenous blood protein Albumin as well as the intravenously injected tracer Dextran-FITC from the retinal vasculature has been observed, and this leakage spatiotemporally correlates with secondary cone degeneration^59^. Vascular leakage is associated with many neurodegenerative diseases^60^, and recent work has demonstrated that reducing leakage can improve retinal ganglion cell survival in a mouse model of glaucoma^61^, raising the possibility that leakage may directly contribute to the death of nearby neurons. However, whether vascular leakage contributes causally to secondary cone degeneration in RP, or instead represents an independent feature of disease progression, remains unknown.

Here, we investigated whether vascular leakage contributes to secondary cone degeneration in the rapidly degenerating rd1 mouse model of RP. We first characterized the temporal and spatial relationship between vascular remodeling, leakage, and cone loss. Next, through pharmacological inhibition of VEGF signaling, a known regulator of vessel permeability^62^, we significantly reduced vascular leakage, which led to an increase in cone survival, supporting a causal contribution of leakage to secondary cone degeneration. We next utilized Retinoic Acid (RA) signaling manipulations as a molecular toggle to either promote cone survival (RA gain-of-function) or exacerbate cone degeneration (RA loss-of-function) and examined their effects on vascular leakage. We found that activation of RA signaling in Muller glia mediated not only nearby cone survival but also vascular pruning and reduction in leakage. Moreover, by genetically inducing leakage either through *Ndp* knockout or *Vegfa* overexpression, we significantly attenuated RA-mediated cone survival, demonstrating that the cone survival effect of RA signaling is dependent, at least in part, on its ability to prune the vasculature, thereby reducing blood leakage. Together, these complementary pharmacological and genetic approaches are in line with the hypothesis that vascular leakage contributes to secondary cone degeneration in a mouse model of RP.

## RESULTS

### The spatial and temporal correlation between vascular leakage and cone degeneration in mouse models of RP

To determine whether vascular leakage contributes to secondary cone degeneration, we first sought to characterize the kinetics of vascular remodeling and leakage in mouse models of RP. As a proof of concept, we used the rd1 mouse model, given its well-characterized rapid disease progression. The rd1 mouse model of RP contains an intronic viral insertion and a premature stop codon in exon 7 of the rod-specific *Pde6b* gene^63^. Since Pde6b is only expressed in rods^64^, the cones are genetically spared. Nevertheless, as in many rodent RP models, secondary cone degeneration follows after the primary degeneration of rods (**Figure 1A**). Rods degenerate as a direct result of the mutation starting around P11, and by P20 they are almost completely lost^64^ (**Figure 1B**). At approximately P20, cone degeneration initiates from center to periphery. The rapid disease progression makes rd1 well suited for testing temporary manipulations of blood-retinal barrier (BRB) integrity and their effects on cone survival compared with models in which the slower kinetics of cone degeneration could obscure the effects of short-term BRB restoration.

**Figure 1:**
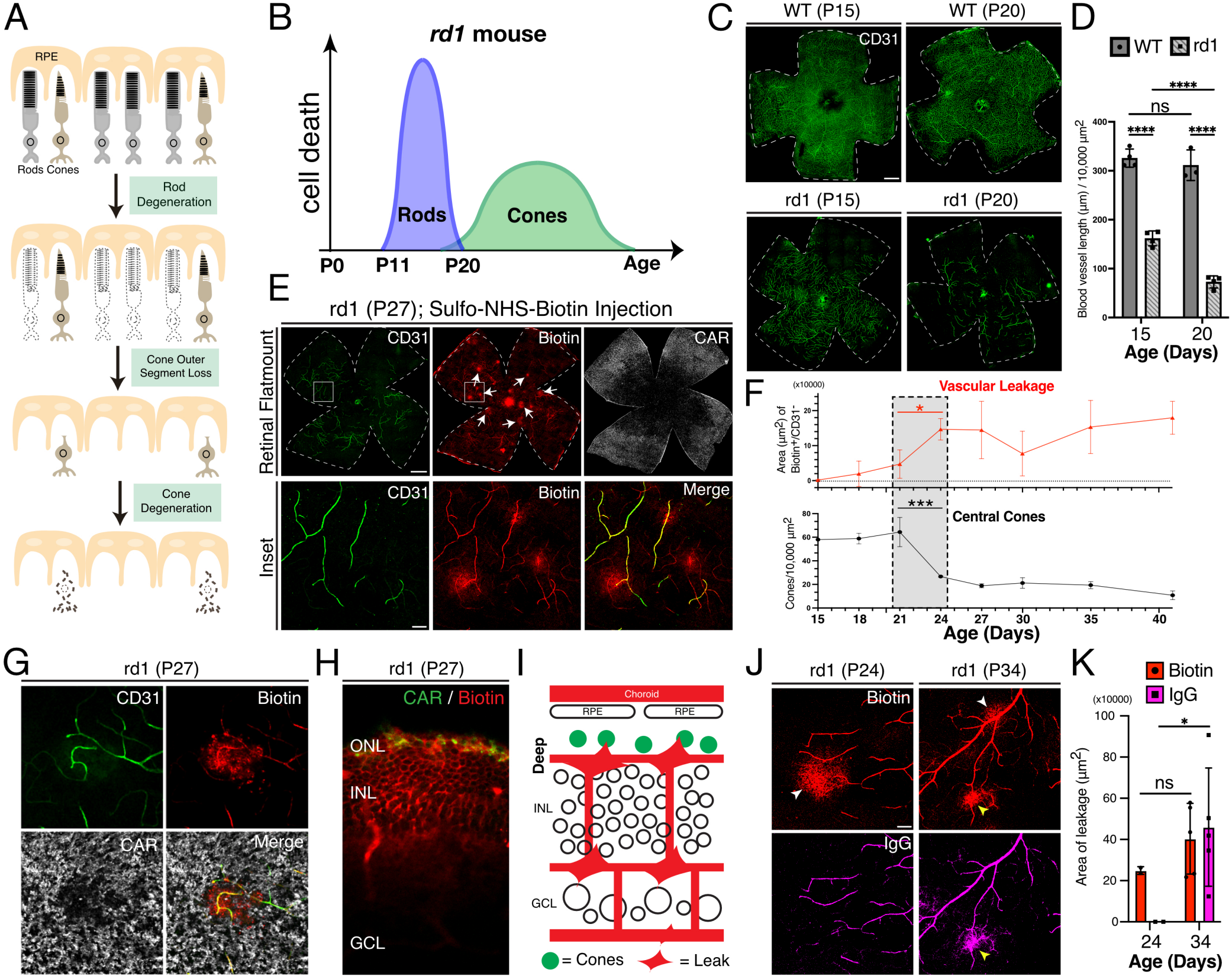
Vascular leakage spatiotemporally correlates with secondary cone degeneration in the rd1 mouse model of RP. (**A**) Schematic showing the progression of rod and cone degeneration in mouse models of RP. (**B**) Timeline of rod and cone degeneration in the rd1 mouse model of RP. (**C**) Retinal flatmount immunofluorescence with an antibody against the endothelial marker CD31 from rd1 and WT (CD-1) at P15 and P20. (**D**) Quantification of CD31^+^ vessel density in the deep vascular plexus (blood vessel length [*µ*m] per 10,000 *µ*m^2^ of retinal area) for rd1 and WT at P15 and P20 (n = 3–4 each). Two-way ANOVA, genotype: F(1,11) = 398.2, p *<* 0.0001; age: F(1,11) = 26.32, p = 0.0003; genotype × age interaction: F(1,11) = 13.70, p = 0.0035; Multiple comparisons test, WT vs. rd1 at P15: p *<* 0.0001, WT vs. rd1 at P20: p *<* 0.0001, WT P15 vs. P20: p = 0.3512, rd1 P15 vs. P20: p *<* 0.0001). (**E**) Retinal flatmount immunofluorescence with antibodies/dyes against CD31 (left), Biotin (middle), and Cone Arrestin (CAR, right) from an rd1 mouse at P27 intravenously injected with Sulfo-NHS-Biotin prior to euthanasia. Whole retinal flatmount (top row) and zoomed inset of a leakage area (bottom row). Arrows show extravascular Sulfo-NHS-Biotin. (**F**) (Top) Quantification of vascular leakage (Biotin^+^/CD31^-^ area [*µ*m^2^ × 10,000]) based on fluorophore-conjugated streptavidin in retinal flatmounts from rd1 mice injected with Sulfo-NHS-Biotin and euthanized at 8 time points between P15 and P41 (n = 2–10 for each time point). One-way ANOVA, F(7,41) = 7.766, p *<* 0.0001; Multiple comparisons test, P15 vs. P18: p = 0.9903, P15 vs. P21: p = 0.5460, P15 vs. P24: p = 0.0220). (Bottom) Quantification of central CAR^+^ cones/10,000 *µ*m^2^ from retinal flatmount immunofluorescence of rd1 mice between P15 and P41 (n = 2–10 for each time point). One-way ANOVA, F(7,36) = 64.88, p *<* 0.0001; Multiple comparisons test, P15 vs. P18: p= 0.9041, P15 vs. P21: p = 0.2067, P15 vs. P24: p = 0.0001, P15 vs. P27: p *<* 0.0001, P15 vs. P30: p *<* 0.0001, P15 vs. P35: p *<* 0.0001, P15 vs. P41: p *<* 0.0001). Grey box represents the time points between which there is the first significant decrease in central cone density and increase in vascular leakage. (**G**) Zoomed inset of retinal flatmount immunofluorescence with antibodies against CD31 (top left) and CAR (bottom left) and with fluorophore-conjugated streptavidin (Biotin, top right) showing a leakage region overlapping with an area mostly devoid of CAR^+^ cones in an rd1 mouse injected with Sulfo-NHS-Biotin at P27. (**H**) Retinal cryosection immunofluorescence with an antibody against CAR and with fluorophore-conjugated Streptavidin (Biotin). (**I**) Schematic of an rd1 retina section after rods have degenerated showing vascular leakage in the intermediate and deep vascular plexuses that spans the length of the INL and impinges upon the remaining cones in the ONL. (**J**) Zoomed inset of retinal flatmount immunofluorescence with an antibody against IgG (magenta, bottom) and with fluorophore-conjugated Streptavidin (red, top) from rd1 mice injected with Sulfo-NHS-Biotin either at P24 (left) or P34 (right). White arrowheads denote regions of extravascular Sulfo-NHS-Biotin without corresponding extravascular IgG. Yellow arrowheads denote regions of overlapping extravascular Sulfo-NHS-Biotin and IgG. (**K**) Quantification of Sulfo-NHS-Biotin and IgG vascular leakage at P24 and P34, respectively (P24: n = 2, P34: n = 5). Two-way ANOVA, age: F(1,10) = 6.010, p = 0.0342; leakage readout: F(1,10) = 0.5937, p = 0.4588; age ×leakage readout interaction: F(1,10) = 1.489, p = 0.2503. Multiple comparisons, Biotin at P24 vs. P34: p = 0.4044, IgG at P24 vs. P34: p = 0.0267. Scale bars; 500 *µ*m (C,E whole retinas), 50 *µ*m (E inset, J). Statistical significance notation: *p *<* 0.05, **p *<* 0.01, ***p *<* 0.001, ****p *<* 0.0001.

We first examined whether rod degeneration is accompanied by remodeling of the retinal vasculature. To this end, we performed immunofluorescence of retinal flatmounts at P15 and P20, ages at which rods are degenerating in rd1 mice, using an antibody against CD31, an endothelial cell marker. Using confocal imaging, we visualized the deep vascular plexus, the inner retinal vasculature in the Outer Plexiform Layer (OPL) closest to the photoreceptors. In line with previous publications^49,65^, wildtype retinas were fully vascularized by P15 and remained as such at P20 (Mean blood vessel length per area [*µ*m/10,000 *µ*m^2^] *±* SD: P15: 325.77 *±* 18.63; P20: 311.36 *±* 31.24) (**Figure 1, C and D**). In contrast, immunofluorescence of retinal flatmounts from rd1 mice revealed significantly sparser vasculature in the deep vascular plexus at P15, when rods are rapidly degenerating, with further vessel loss by P20 near the completion of rod degeneration (Mean blood vessel length per area [*µ*m/10,000 *µ*m^2^] *±* SD: P15: 161.83 *±* 15.11; P20: 72.75 *±* 12.31) (**Figure 1, C and D**). These results were consistent with a previous study on rd1 mice demonstrating an initial degeneration of the deep vascular plexus between P13 and P15 with further vessel loss between P15 and P21^52^. To determine whether this reduction reflected vessel pruning or incomplete development, we stained for Collagen IV, a basement membrane protein that persists after vessels are pruned^66,67^. Consistent with active pruning, rd1 retinas contained abundant Collagen IV^+^/CD31^*−*^ “empty sleeves”, a hallmark of regressed blood vessels, which were rarely present in wildtype retinas (**Supplementary Figure S1, A and B**).

Because rod degeneration in the rd1 mouse model overlaps with postnatal vascular development (P11 – P20), this early vessel pruning could reflect either impaired vascular development or degeneration-induced pruning. We therefore analyzed CD31 immunofluorescence in retinal flatmounts from the slower-degenerating Rho^-/-^ model, in which retinal vascular development is completed before rods begin to degenerate. At P40, during early rod degeneration and approximately 3 weeks after the retinal vasculature fully develops, the deep vascular plexus was fully vascularized in Rho^-/-^ mice and remained so through P60. However, between P60 and P120 during the course of rod degeneration, blood vessels became progressively sparser (**Supplementary Figure S1, C and D**). This indicates that in Rho^-/-^, the deep vascular plexus develops normally but prunes after the late stages of rod degeneration, suggesting that rod degeneration in mouse models of RP induces vessel pruning. Strikingly, in both rd1 and Rho^-/-^ retinas, at time points at which blood vessels were pruned, we consistently observed a discrete region that is almost completely devoid of blood vessels that is not present in wildtype retinas (**Figure 1C, Supplementary Figure S1C**). To determine the position of the retina that this region corresponds to, we marked the dorsal/ventral axis of eyes prior to enucleation and performed flatmount immunofluorescence with antibody against CD31. Notably, in both rd1 and Rho^-/-^ retinas, the dorsal side of the retina was largely devoid of blood vessels in the deep vascular plexus (**Supplementary Figure S1E**). Together, these findings indicate that vascular pruning occurs throughout the retina during rod degeneration, with more severe pruning on the dorsal side.

Given the extensive vascular remodeling of the deep vascular plexus in the rd1 mouse model, we next asked whether BRB integrity is compromised^59,68,69^. To test this, we intravenously injected Sulfo-NHS-Biotin (0.44 kDa), a commonly used blood tracer^70^, 20 minutes prior to euthanasia and visualized its distribution within the deep vascular plexus in retinal flatmounts together with the cone marker, Cone Arrestin (CAR). At P15, a time at which rods are degenerating, but not cones, Sulfo-NHS-Biotin was confined to CD31^+^ blood vessels (**Supplementary Figure S2A**), indicating that the BRB remains intact during the midpoint of rapid rod degeneration. In contrast, at P27, a time at which rods have completely degenerated and cones are rapidly degenerating in the central retina, Sulfo-NHS-Biotin was detected in discrete regions outside of the blood vessels, as outlined by CD31 (**Figure 1E**, arrows). To determine whether a temporal correlation exists between vascular leakage and cone degeneration, we quantified the number of cones and the area of leakage every three days between P15 and P41 (**Figure 1F**). From P15 to P21, Sulfo-NHS-Biotin was detectable only at low levels outside the vasculature. However, by P24, we found an increase in the leakage area compared to the P15 baseline (Mean area [*µ*m^2^ x 10,000] extravascular biotin *±* SD: P15: 0.17 *±* 0.21; P24: 14.68 *±* 3.07). Moreover, significant leakage remained at relatively stable levels after P24, even as late as P80 (**Supplementary Figure S2B**). Interestingly, the number of CAR^+^ central cones did not change between P15 and P21, but at P24, there was a significant reduction in cone number (Mean cones/area [*µ*m/10,000 *µ*m^2^] *±* SD: P15: 56.46 *±* 6.36; P24: 26.65 *±* 0.60) (**Figure 1F**). Cone loss continued to progress through later time points, though less rapidly between P30 and P40. Together, these findings indicate that the onset of both vascular leakage and secondary cone death occurs between P21 and P24, and leakage persists as cones degenerate during later time points. Therefore, there is a temporal correlation between leakage and cone degeneration in rd1. This prompted us to ask whether they spatially correlate. In rd1, as in other RP models, cones in the central retina degenerate more rapidly than in the peripheral retina, where cones often survive long-term^30-40^. Therefore, we quantified Sulfo-NHS-Biotin leakage in the peripheral vs. the central region of retinal flatmounts (**Supplementary Figure S2C**). Although we occasionally observed peripheral leakage, at every time point there was significantly more central leakage, with leakage being almost exclusively localized to the center at most time points (**Supplementary Figure S2D**). Thus, leakage is mostly confined to the central retina, where cones degenerate rapidly, and is excluded from the peripheral retina where cones survive long-term, indicating a spatial correlation between leakage and cone loss. Consistent with this spatial correlation, we frequently observed regions with extensive leakage that were associated with areas largely devoid of surviving cones (**Figure 1G**).

Given the spatial correlation between vascular leakage and cone loss, we next asked whether cones are directly exposed to the leakage of the blood tracer. Based on our confocal imaging of retinal flatmounts, it was difficult to determine whether leakage impinges upon remaining cones. Therefore, we visualized Sulfo-NHS-Biotin in retinal sections with an antibody against CAR. With this approach, we frequently observed extravascular Sulfo-NHS-Biotin in the INL, and strikingly, it also overlapped with CAR^+^ cones in the remaining ONL (**Figure 1H**), indicating that, while leaked materials are not layer-specific, they do impinge upon the surviving cones (**Figure 1I**). Given that Sulfo-NHS-Biotin spanned from the ONL across the INL, we next investigated whether leakage occurs in the intermediate and superficial vascular plexuses, located in the Inner Nuclear/Plexiform Layers (INL/IPL) and Ganglion Cell Layer (GCL), respectively. To this end, we visualized Sulfo-NHS-Biotin in retinal flatmounts using confocal imaging to assess each layer of vasculature. Extravascular Sulfo-NHS-Biotin was present in the intermediate vascular plexus, and to a much lesser extent in the superficial vascular plexus (**Supplementary Figure S2E**). Notably, all regions of leakage in the intermediate vascular plexus were adjacent to regions of leakage in the deep vascular plexus. Furthermore, leakage consistently spanned the length of the ONL to the INL/IPL without unique plexus-specific occurrences of leakage. It is unclear whether leakage originates from vessels in the deep vascular plexus, intermediate vascular plexus, or both. We also cannot rule out contributions of the choroidal vasculature to leakage in the ONL and INL, as reported previously^59^. Together, these findings demonstrate that vascular leakage is present throughout the ONL and INL in rd1 and impinges upon remaining cones in the ONL, potentially exposing degenerating cones to blood-derived molecules.

To complement our leakage characterization with Sulfo-NHS-Biotin, we sought to confirm that endogenous blood proteins also leak in rd1. To this end, we performed immunofluorescence with an antibody against IgG (160 kDa) on retinal flatmounts from rd1 mice that were injected with Sulfo-NHS-Biotin. At P24, the first time point at which we previously observed significant leakage of Sulfo-NHS-Biotin, IgG was confined to CD31^+^ blood vessels even in regions where Sulfo-NHS-Biotin leaked (**Figure 1J**). However, at P34, we observed similar levels of both extravascular Sulfo-NHS-Biotin and extravascular IgG (**Figure 1, J and K**). Therefore, both injected blood tracers and endogenous blood proteins leak into the retinal parenchyma in rd1, although leakage of IgG is delayed compared to Sulfo-NHS-Biotin. Given the size difference between IgG and Sulfo-NHS-Biotin (160 kDa vs. 0.44 kDa), this result suggests earlier events of leakage are more size-restrictive.

Finally, we sought to confirm that leakage occurs irrespective of the causal RP gene. To this end, we intravenously injected Sulfo-NHS-Biotin into Rho^-/-^ mice and visualized leakage in retinal flatmounts. In parallel, we performed immunofluorescence with an antibody against CAR to assess secondary cone degeneration. The number of central CAR^+^ cones began to decrease between P60 and P90 (**Supplementary Figure S3, A and B**). Moreover, consistent with previously reported vascular abnormalities in Rho^-/-^ mice^53^, we observed extravascular Sulfo-NHS-Biotin starting at P60, which persisted until the latest time point tested, P120 (**Supplementary Figure S3, A and B**). Therefore, vascular leakage is associated with secondary cone degeneration irrespective of the causal RP gene.

### Vegf inhibition reduces leakage and preserves cones in rd1 mice

The close spatiotemporal association between vascular leakage and cone loss in rd1 prompted us to ask whether vascular leakage contributes causally to secondary cone degeneration. To test this, we aimed to reduce vascular leakage and determine whether secondary cone loss is ameliorated. One possible strategy to reduce leakage was to inhibit VEGF signaling, given the well-established role of the pathway in promoting vessel permeability and the common use of anti-VEGF drugs in patients to treat retinal diseases associated with leakage such as wet AMD and macular edema^71,72^. To determine whether VEGF signaling would be an appropriate target to reduce leakage in rd1, we sought to determine whether the VEGF ligand Vegfa is expressed in rd1 during the course of leakage. To this end, we analyzed *Vegfa* expression at P27, an early timepoint at which significant leakage is present in rd1, using single-molecule Fluorescent In Situ Hybridization (SABER-FISH)^73^. We first performed SABER-FISH using a probe set targeting *Vegfa* on retinal flatmounts. Compared to the no probe control, there was notable fluorescence with the *Vegfa* probe set throughout the retina (**Figure 2A**), indicating that *Vegfa* is expressed in rd1 mice at P27. To assess which retinal layers *Vegfa* is expressed in, we performed SABER-FISH on retinal sections and observed notable *Vegfa* expression in both the INL and GCL (**Figure 2A**). Together, these results indicate that *Vegfa* is expressed while leakage occurs in rd1, suggesting that VEGF signaling may be an appropriate target to reduce leakage.

**Figure 2:**
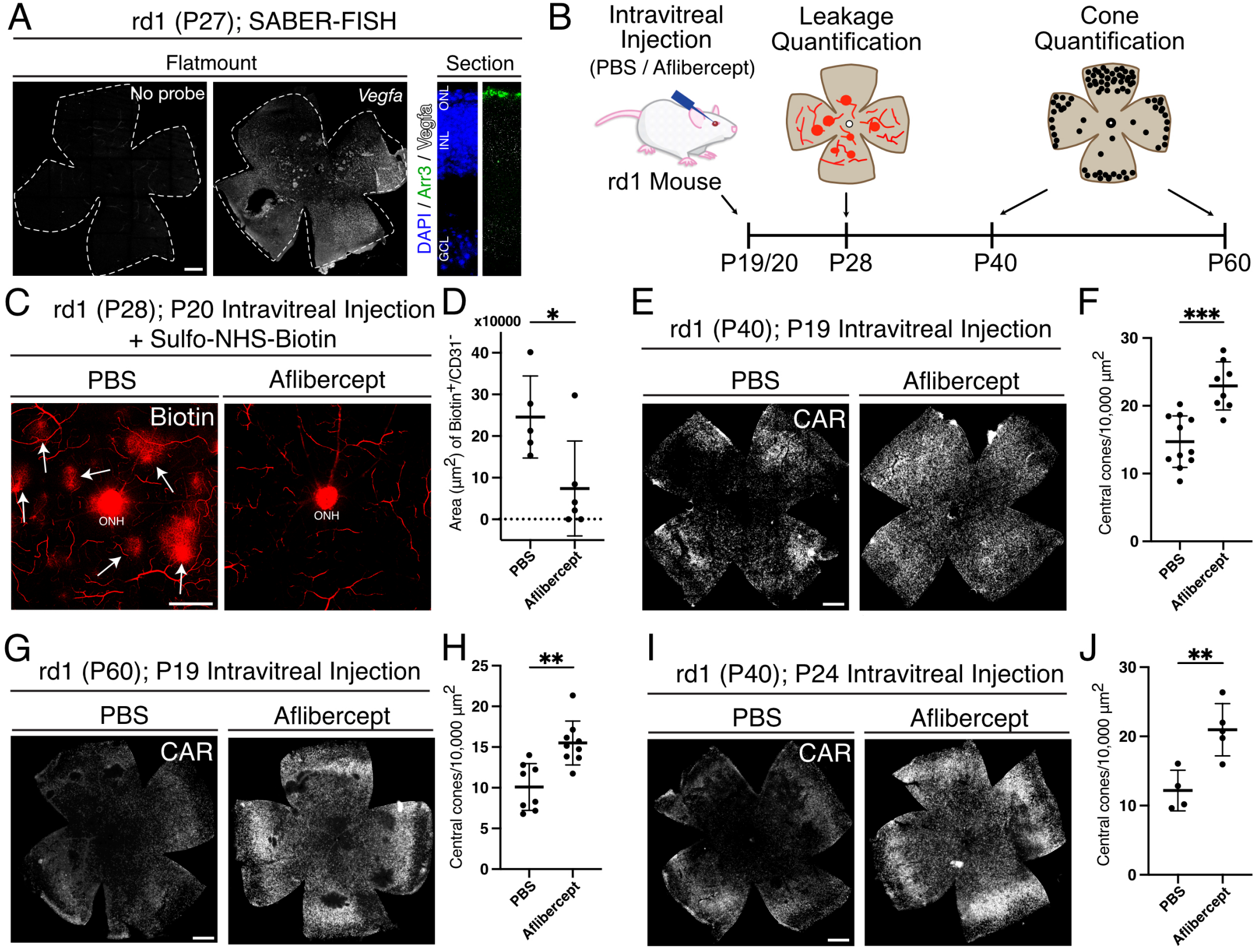
Vascular leakage spatiotemporally correlates with secondary cone degeneration in the rd1 mouse model of RP. (**A**) Single-molecule SABER FISH on P27 rd1 retinas: No probe control and probes against *Vegfa* in flatmounts (left), probes against *Vegfa* and *Arr3* with DAPI (blue) in a cryosection (right). (**B**) Schematic showing the Aflibercept injection strategy and the time points for leakage and cone quantification. (**C**) Central zoomed inset of a flatmount with fluorophore-conjugated streptavidin from a P28 rd1 mouse that received a P20 intravitreal injection of PBS (left) or Aflibercept (right) and an intravenous injection of Sulfo-NHS-Biotin prior to euthanasia. (**D**) Quantification of total extravascular Sulfo-NHS-Biotin (Area [*µ*m^2^] of Biotin^+^/CD31^-^) in injected rd1 mice euthanized at P28 (PBS: n = 5, Aflibercept: n=6, Mann-Whitney test, p = 0.0498). (**E**) Retinal flatmount immunofluorescence with an antibody against CAR at P40 from rd1 mice injected at P19 with PBS (left) or Aflibercept (right). (**F**) Quantification of CAR^+^ cones from four sampled central regions (central cones/10,000 *µ*m^2^) in injected rd1 mice euthanized at P40 (PBS: n = 11, Aflibercept: n = 8, Student’s two-tailed t-test, p = 0.0002). (**G**) Retinal flatmount immunofluorescence with an antibody against CAR from rd1 mice euthanized at P60 and injected at P19 with PBS (left) or Aflibercept (right). (**H**) Quantification of CAR^+^ cones from four sampled central regions (central cones/10,000 *µ*m^2^) in injected rd1 mice euthanized at P60 (PBS: n = 8, Aflibercept: n = 9, Student’s two-tailed t-test, p = 0.0012). (**I**) Retinal flatmount immunofluorescence with an antibody against CAR at P40 from rd1 mice injected at P24 with PBS (left) or Aflibercept (right). (**J**) Quantification of CAR^+^ cones from four sampled central regions (central cones/10,000 *µ*m^2^) in injected rd1 mice euthanized at P60 (PBS: n = 4, Aflibercept: n = 5, Student’s two-tailed t-test, p = 0.0067). Scale bars; 500 *µ*m (A, C, E, G, I). Statistical significance notation: *p *<* 0.05, **p *<* 0.01, ***p *<* 0.001.

We first chose to inhibit VEGF signaling pharmacologically to reduce leakage and determine whether cone loss is ameliorated. To this end, we intravitreally injected rd1 mice at P19 or P20, immediately preceding leakage and secondary cone death, with either PBS or Aflibercept (114.3 mg/mL), a VEGF decoy receptor that inhibits VEGF signaling in both humans and mice^74–76^. To determine whether Aflibercept effectively reduced leakage in rd1 mice, we intravenously injected mice with the Sulfo-NHS-Biotin blood tracer prior to euthanasia at P28, approximately one week after Aflibercept treatment, and visualized tracer localization in retinal flatmounts (**Figure 2B**). Strikingly, in contrast to PBS-injected littermates, Aflibercept-injected retinas displayed very few areas of Sulfo-NHS-Biotin outside of CD31^+^ blood vessels (Mean area [*µm*^2^ *×* 10, 000] extravascular biotin *±* SD: PBS: 24.58 *±* 9.84; Aflibercept: 7.41 *±* 11.40) (**Figure 2, C and D**). This indicates that intravitreal injection of Aflibercept effectively reduces vascular leakage in the rd1 mouse model.

We therefore asked whether reducing leakage with Aflibercept affected secondary cone death. To this end, we intravitreally injected rd1 mice with PBS or Aflibercept, as previously described, and euthanized mice at P40, a time point at which the majority of central cones are normally lost in rd1 mice. We then performed immunofluorescence with an antibody against CAR and quantified CAR^+^ cones in central retinas (**Figure 2B**). PBS-injected mice displayed sparse CAR staining in the central retina, reflecting the expected cone loss in rd1. Strikingly, the central retinas of Aflibercept-treated rd1 mice had significantly more CAR^+^ cones than those of PBS-injected littermates (Mean cones/area [cones/10,000 *µ*m^2^] *±* SD: PBS: 14.70 *±* 3.80; Aflibercept: 22.94 *±* 3.55) (**Figure 2, E and F**). Moreover, when we performed the same injections and euthanized mice at P60, Aflibercept-injected mice also retained a significantly higher density of cones (Mean cones/area [Cones/10,000 *µ*m^2^] *±* SD: PBS: 9.56 *±* 2.72; Aflibercept: 14.68 *±* 2.55) (**Figure 2, G and H**). Importantly, PBS- and Aflibercept-injected rd1 mice had the same number of cones at P21 shortly following injections (**Supplementary Figure S4, A and B**), indicating that Aflibercept does not increase cone abundance prior to degeneration but instead preserves cones during the degenerative phase up until at least P60. We also injected rd1 mice with two other commonly used anti-VEGF treatments, Bevacizumab and Faricimab-svoa. Unlike Aflibercept, these treatments did not affect the number of cones at P40 (**Supplementary Figure S4C**), which was unsurprising as they are not cross-reactive with mouse VEGF ligands^77^ and thus should not reduce vascular leakage in mice. Together, these findings suggest that reducing vascular leakage promotes cone survival in rd1 and support a causal contribution of leakage to secondary cone degeneration.

In these experiments, Aflibercept was injected just prior to the onset of leakage and secondary cone death. Thus, it is unclear if Aflibercept protects cones exclusively by preventing/delaying the onset of leakage or if Aflibercept can protect cones once leakage has been initiated. To test whether Aflibercept can preserve the remaining cones after the onset of leakage and cone death, we injected rd1 mice at P24, the first time-point at which there is significant leakage and significant central cone loss. We euthanized mice at P40 and visualized cone survival using immunofluorescence with an antibody against CAR in retinal flatmounts. In PBS-injected mice, we observed the expected loss of central cones, but significantly more cones were present in the central retinas of Aflibercept-injected mice (Mean cones/area [cones/10,000 *µ*m^2^] *±* SD: PBS: 12.18 *±* 2.95; Aflibercept: 20.9657 *±* 3.77) (**Figure 2, I and J**). Thus, Aflibercept can preserve the remaining cones even after the onset of leakage and secondary cone death. These findings suggest that vascular leakage contributes causally not only to the initiation of cone degeneration but also to the ongoing cone loss during disease progression.

Although Aflibercept significantly preserved cones at P60, there were fewer cones in the central retinas of Aflibercept-injected mice at P60 compared to Aflibercept-injected mice at P40. This indicates that cones degenerate between P40 and P60 even with Aflibercept treatment. This could be due to waning effects of a single dose of Aflibercept on leakage over time. To determine the duration of Aflibercept-induced reduction in vascular permeability, we performed intravitreal injections of Aflibercept and measured the extent of leakage between P30 and P40. In PBS-injected controls, we observed extravascular Sulfo-NHS-Biotin at P31, P34, and P37, consistent with the ongoing leakage we observed previously after P30 in uninjected mice. Contrary to our findings at P28, in Aflibercept-injected mice, we observed extravascular Sulfo-NHS-Biotin at P31, P34, and P37, with no significant difference in leakage compared to PBS-injected littermates (**Supplementary Figure S5, A and B**). This indicates that the effects of a single dose of Aflibercept wane shortly following P28. We therefore asked whether a second dose of Aflibercept could have a more prolonged effect on cone survival. To test this, we performed two intravitreal injections per mouse at P20 and P40, respectively, and euthanized at P60. Mice either received two PBS injections (2X PBS), an Aflibercept injection at P20 followed by a PBS injection at P40 (Aflibercept/PBS), or two Aflibercept injections (2X Aflibercept) (**Supplementary Figure S5C**). With this approach, we did not observe any differences in cone survival amongst the three conditions (**Supplementary Figure S5D**), and often observed damaged retinas that were not seen with single injections. This suggests that a second intravitreal injection was not well tolerated by rd1 mice and likely led to retinal damage, obscuring any potential cone-protective effect of a second dose of Aflibercept. Taken together, these findings demonstrate that pharmacological inhibition of VEGF signaling temporarily reduces vascular leakage and reduces central cone degeneration in the rd1 mouse model of RP. This suggests that vascular leakage contributes causally to secondary cone degeneration.

### Cone-preserving Retinoic Acid signaling prunes blood vessels and reduces leakage

We next sought an orthogonal, VEGF-independent, genetic approach to corroborate the causal relationship between vascular leakage and secondary cone death. To this end, we took advantage of Retinoic Acid (RA) signaling manipulations as a molecular toggle to control cone degeneration and survival (**Figure 3A**). We and others previously established that Aldh1a1, an enzyme that converts all-trans-retinal into RA, is expressed in dorsal Muller glia^41,78^. Importantly, abolishing endogenous RA signaling via Muller glia-specific knockout of Aldh1a1 in rd1 mice leads to a loss of cones in the dorsal retina, where cones normally are more resilient to degeneration. This indicates that endogenous RA signaling in Muller glia protects nearby cones from degeneration in the dorsal retina. Conversely, ectopic activation of the pathway via overexpression of the constitutively active RA receptor, RARa-VP16, is sufficient to promote the survival of nearby cones in the central retina^41^. Thus, genetic manipulation of RA signaling provides a unique system to induce dorsal cone loss (RA loss-of-function) or central cone survival (RA gain-of-function). Therefore, we took advantage of this system to determine whether these effects are mediated by changes in vascular leakage.

**Figure 3:**
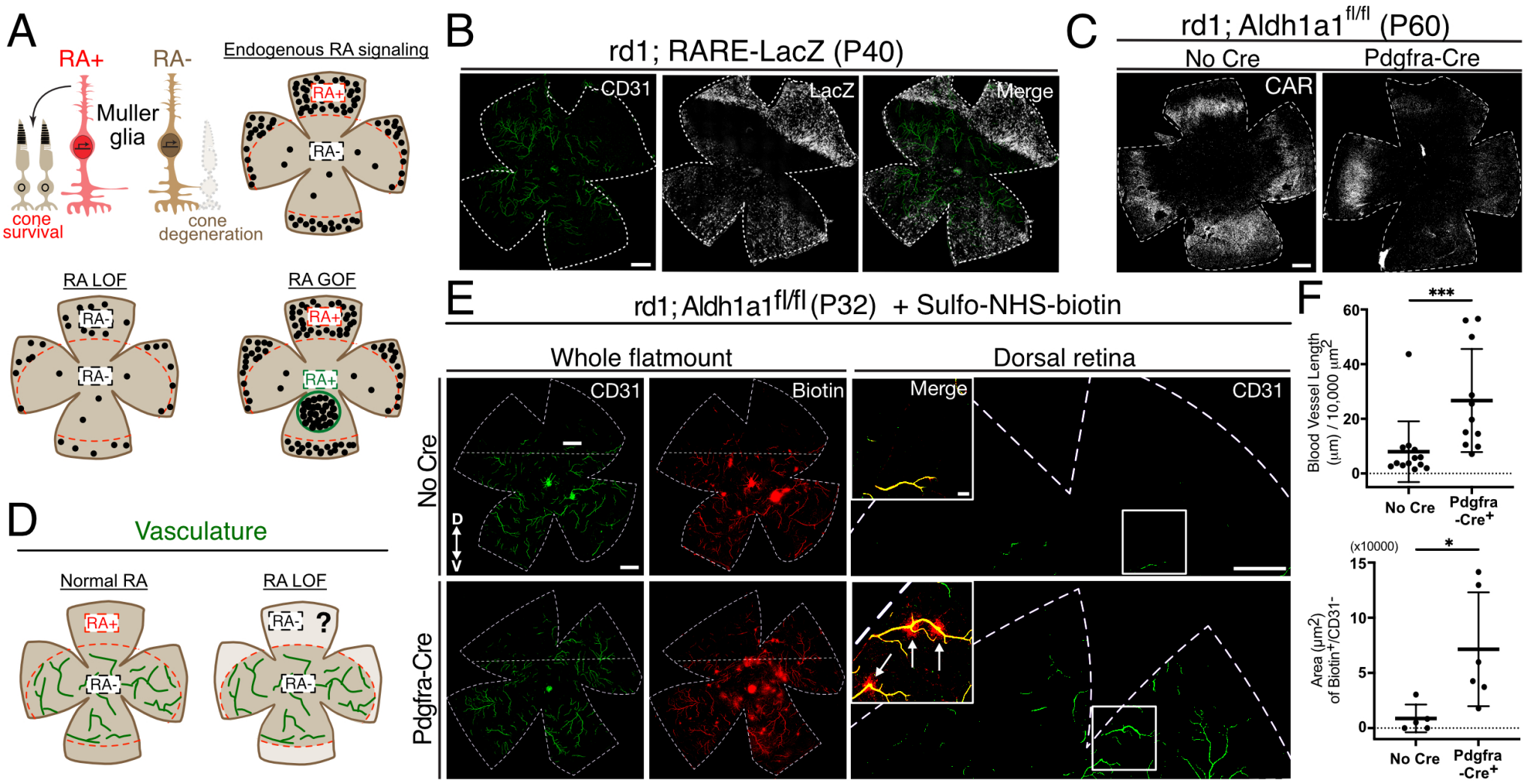
Endogenous Retinoic Acid signaling is necessary to prune blood vessels and reduce vascular leakage in the dorsal retina of rd1 mice. (**A**) Schematic showing Retinoic Acid (RA) signaling in Muller glia as a molecular toggle to non-autonomously control cone survival and degeneration in rd1 mice. (**B**) Retinal flatmount immunofluorescence with antibodies against CD31 and *β*-galactosidase from rd1; RARE-LacZ mouse at P40. (**C**) Retinal flatmount immunofluorescence with an antibody against CAR from P60 rd1; Aldh1a1^fl/fl^ mice without Cre (left) and with a Muller glia Pdgfra-Cre (right). (**D**) Schematic to determine whether endogenous RA signaling is necessary for the pruning of dorsal blood vessels. (**E**) Retinal flatmount immunofluorescence with an antibody against CD31 and with fluorophore-conjugated streptavidin from P32 rd1; Aldh1a1^fl/fl^ mice intravenously injected with Sulfo-NHS-Biotin prior to euthanasia without Cre (top row) and with Pdgfra-Cre (bottom row). Flatmounts are oriented with the dorsal region facing up. The left four panels are whole retinas, and the right two panels are cropped magnified images of the dorsal retina. Arrows in the merged insets denote areas of extravascular Sulfo-NHS-Biotin. (**F**) Quantification of the dorsal vasculature (Blood Vessel Length [*µ*m] / 10,000 *µ*m^2^) in P32 – P42 rd1; Aldh1a1^fl/fl^ mice (No Cre: n = 13, Pdgfra-Cre^+^: n = 11, Mann-Whitney test, p = 0.0002) (Top). Quantification of dorsal extravascular Sulfo-NHS-Biotin (Area [*µ*m^2^] of Biotin+/CD31-) in P32 – P42 rd1; Aldh1a1^fl/fl^ mice (No Cre: n = 5, Pdgfra-Cre^+^: n = 6, Student’s two-tailed t-test, p = 0.0274) (Bottom). Scale bars; 500 *µ*m (B, C, E), 50 *µ*m (E, merged inset). Statistical significance notation: *p *<* 0.05, ***p *<* 0.001.

In both the rd1 and Rho^-/-^ RP models, deep vascular plexus vessels were pruned throughout the retina, but the most dramatic pruning occurred in the dorsal region of the retina (**Supplementary Figure S1E**). As previous studies have shown that endogenous RA signaling is specifically active in the dorsal region of the adult mouse retina^41,79^, this suggests that the area devoid of blood vessels may overlap with endogenous RA signaling. To confirm this, we crossed a transgenic RARE-LacZ RA signaling reporter mouse with rd1 mice and performed flatmount immunofluorescence with antibodies against CD31 and LacZ. Notably, the dorsal area devoid of CD31^+^ blood vessels overlapped with the LacZ^+^ region (**Figure 3B**), indicating that there is a spatial correlation between endogenous RA signaling and blood vessel pruning. We next sought to confirm that endogenous RA signaling protects dorsal cones from degeneration. To this end, we conditionally knocked out the RA biosynthesis enzyme Aldh1a1 by crossing Aldh1a1^fl/fl^ mice with the Muller glia-specific *Pdgfra-Cre* mice in an rd1 background (Pdgfra-Cre; Aldh1a1^fl/fl^; rd1; henceforth referred to as *Aldh1a1* cKO). Consistent with previous studies^41^, we observed a decrease in CAR^+^ cones in the dorsal region of *Aldh1a1* cKO retinas compared to Cre^-^ control retinas (**Figure 3C**). Thus, given that endogenous RA signaling protects dorsal cones from degeneration in rd1 and spatially correlates with an area devoid of blood vessels, we asked whether RA signaling protects cones by pruning nearby blood vessels, thereby reducing leakage (**Figure 3D**). To test this hypothesis, we intravenously injected *Aldh1a1* cKO and Cre^-^ control littermates with the Sulfo-NHS-Biotin blood tracer prior to euthanasia and performed flatmount immunofluorescence with an antibody against CD31 and imaged Biotin with fluorophore-conjugated streptavidin. As expected, Cre^-^ control retinas displayed the expected loss of CD31^+^ blood vessels on the dorsal side, with very rare regions of extravascular Sulfo-NHS-Biotin. However, *Aldh1a1* cKO retinas had a significantly greater number of CD31^+^ blood vessels in the dorsal region (Mean blood vessel length per area [*µ*m/10,000 *µ*m^2^] *±* SD: - No Cre: 7.97 *±* 11.12; Pdgfra-Cre: 26.69 *±* 18.87) (**Figure 3, E and F**). Moreover, we frequently observed extravascular Sulfo-NHS-Biotin surrounding these dorsal vessels, with a significant increase in dorsal leakage compared to the Cre^-^ control (Mean area [*µ*m^2^ x 10,000] extravascular biotin *±* SD: - No Cre: 0.88 *±* 1.26; Pdgfra-Cre: 7.14 *±* 5.16) (**Figures 3, E and G**). These findings demonstrate that endogenous cone-protective RA signaling is necessary to prune blood vessels and reduce leakage in the dorsal retinas of the rd1 RP model, in line with the hypothesis that blood leakage contributes to secondary cone degeneration.

We next asked whether ectopic activation of RA signaling is sufficient to prune nearby blood vessels, thereby reducing leakage, in the central retina where endogenous RA signaling is inactive. To ectopically activate RA signaling, we electroporated neonatal rd1 pups with plasmids encoding CAG-BFP alone (control) or in combination with CAG-RARa-VP16 (RA gain-of-function), which leads to the overexpression of genetic constructs in postnatally born cell types, including Muller glia (**Figure 4A**). Consistent with previous studies^41^, electroporated patches with RARa-VP16 overexpression contained more cones than non-electroporated adjacent regions in retinal flatmounts from P40 electroporated mice (**Figure 4A**), confirming that ectopic activation of RA signaling is sufficient to promote central cone survival. To determine whether blood vessels are pruned in RARa-VP16-electroporated patches, we performed flatmount immunofluorescence with an antibody against CD31 from electroporated mice at P40 (**Figure 4B**). Within control CAG-BFP-electroporated patches, which are always localized near the central retina where blood vessels are still present, the deep vascular plexus remained vascularized, albeit sparsely. However, the RARa-VP16-electroporated patches contained mostly short blood vessels (**Figure 4C**). Through quantification of total blood vessel length within electroporated patches, we found that there was a significant reduction in the blood vessel length in RARa-VP16 patches compared to control patches (Mean blood vessel length per area [*µ*m/10,000 *µ*m^2^ *±* SD: - BFP: 22.60 *±* 8.56; RARa-VP16: 5.18 *±* 4.10) (**Figure 4D**), consistent with RARa-VP16-induced pruning. The reduction in blood vessels in RARa-VP16-electroporated patches suggests that there should be less leakage. To test this directly, we intravenously injected electroporated mice with Sulfo-NHS-Biotin prior to euthanasia. Indeed, while we observed extravascular Sulfo-NHS-Biotin in control CAG-BFP patches, there was a significant reduction of extravascular Sulfo-NHS-Biotin in RARa-VP16 patches (Mean area [*µ*m^2^] extravascular biotin per BFP^+^ 10,000 *µ*m^2^ *±* SD: - BFP: 359.18 *±* 135.23; RARa-VP16: 84.87 *±* 162.04) (**Figure 4, E and F**). Together, these findings demonstrate that RA signaling, whether through endogenous activation in the dorsal retina or ectopic activation in the central retina, protects cones from secondary degeneration in rd1 and reduces nearby leakage, consistent with a causal relationship between leakage and cone death.

**Figure 4:**
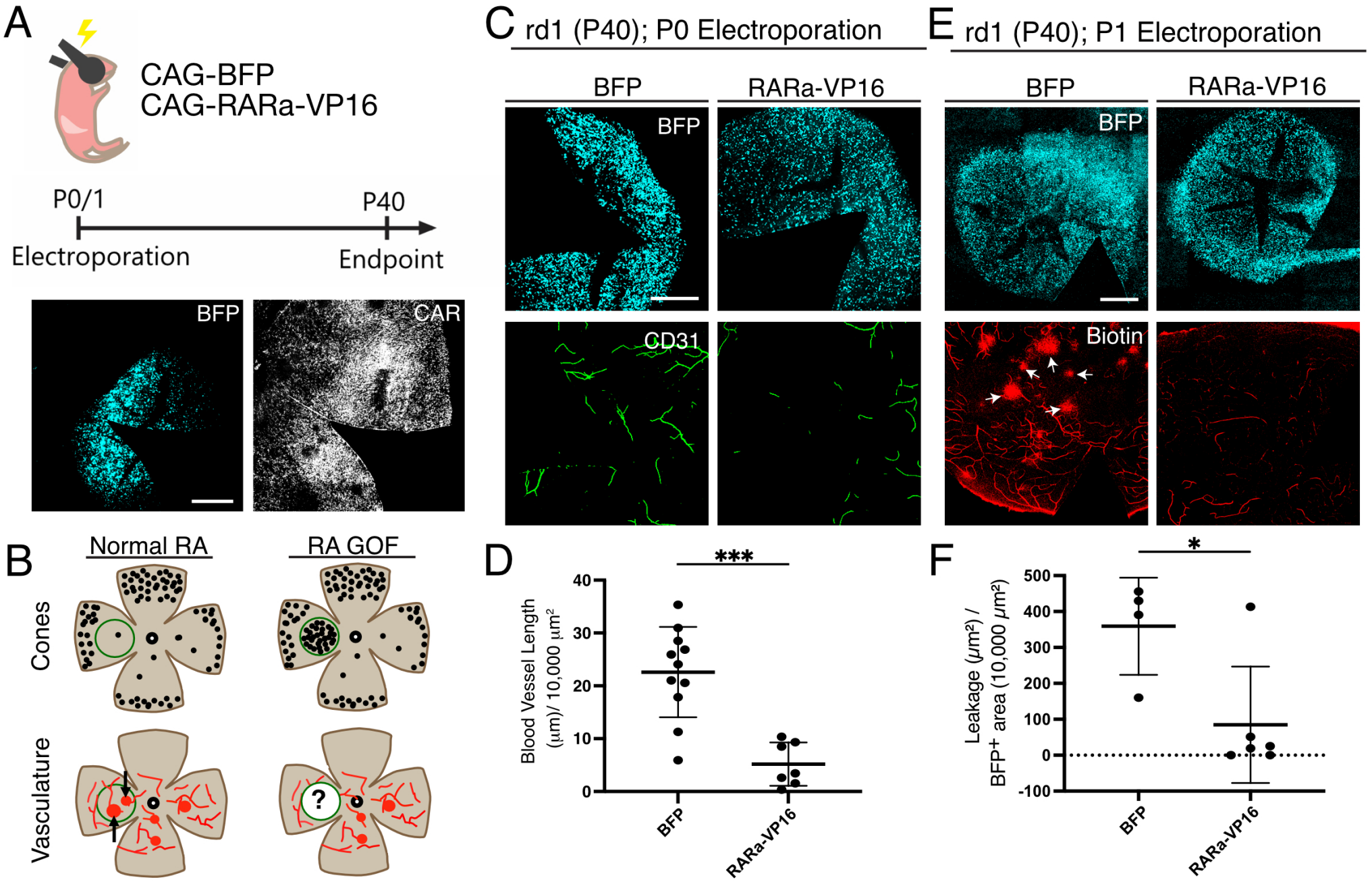
Ectopic Retinoic Acid signaling is sufficient to prune blood vessels and reduce vascular leakage in the central retina of rd1 mice. (**A**) Experimental setup to ectopically activate RA signaling in the central retina of rd1 mice using in vivo electroporation. P0 or P1 neonatal rd1 pups were sub-retinally injected and electroporated with either CAG-BFP alone or CAG-BFP in combination with CAG-RARa-VP16, and euthanized at P40 for analysis. (**B**) Schematic showing our hypothesis that ectopic activation of RA signaling will prune nearby blood vessels, thereby reducing leakage within electroporated patches. (**C**) Zoomed insets of electroporated patches from rd1 mice at P40 that received either CAG-BFP alone (left) or CAG-BFP with CAG-RARa-VP16 (right) in retinal flatmounts. BFP marks the electroporated region (top row). Immunofluorescence with an antibody against CD31 marking blood vessels of the deep vascular plexus (bottom row). (**D**) Quantification of deep vascular plexus vessel density within electroporated patches (Blood Vessel Length [*µ*m] / 10,000 *µ*m^2^) in P40 rd1 mice (BFP: n = 11, RARa-VP16: n = 7, Student’s two-tailed t-test, p = 0.0001). (**E**) Zoomed insets of electroporated patches from Sulfo-NHS-Biotin-injected rd1 mice at P40 that were electroporated with either CAG-BFP alone (left) or CAG-BFP with CAG-RARa-VP16 (right) in retinal retinal flatmounts. BFP marks the electroporated region (top row). Fluorophore-conjugated streptavidin marks the Sulfo-NHS-Biotin blood tracer (bottom row). White arrows denote extravascular Sulfo-NHS-Biotin. (**F**) Quantification of extravascular Sulfo-NHS-Biotin within electroporated patches (Area [*µ*m^2^] of Biotin^+^/CD31^-^ per BFP^+^ area [10,000 *µ*m^2^]) in P40 rd1 mice (BFP: n = 4, RARa-VP16: n = 6, Mann-Whitney test, p = 0.0381). Scale bars; 500 *µ*m (A, C, E). Statistical significance notation: *p *<* 0.05, ***p *<* 0.001.

### The cone-protective effect of Retinoic Acid signaling depends on leakage reduction

While our results suggest that RA signaling may protect cones from secondary degeneration by preventing nearby leakage, it cannot be ruled out that nearby cone survival and leakage reduction are two unrelated independent effects of RA signaling. To determine whether the cone-protective effect of RA signaling is dependent on preventing nearby leakage, we next performed epistasis tests by genetically inducing leakage concomitant with RA activation and testing whether cone survival was affected. Our first strategy was to overexpress Vegfa in combination with RARa-VP16. To this end, we performed *in vivo* electroporation in rd1 pups at P0 with DNA plasmids encoding CAG-BFP, CAG-RARa-VP16, and a Cre-dependent CALNL-Vegfa overexpression construct, with or without CAG-Cre to induce Vegfa expression (**Figure 5A**). Because Vegfa is a master regulator of angiogenesis and promotes vascular permeability, we hypothesized that ectopic Vegfa expression would counteract the vascular pruning induced by RA activation and promote leakage (**Figure 5B**). Indeed, based on flatmount immunofluorescence at P40, RARa-VP16/Vegfa patches exhibited a significant increase in the number of CD31^+^ blood vessels (Mean blood vessel length [*µ*m] per BFP^+^ area [10,000 *µ*m^2^] *±* SD: - No Cre: 8.64 *±* 5.30; CAG-Cre: 24.50 *±* 8.62) and area of Sulfo-NHS-Biotin leakage (Mean area [*µ*m^2^] extravascular biotin per BFP^+^ 10,000 *µ*m^2^ *±* SD: - No Cre: 284.13 *±* 440.65; CAG-Cre: 1270.74 *±* 627.36) compared with RARa-VP16 without Vegfa control patches (**Figure 5, C and D**). To determine whether the increased leakage induced by Vegfa expression was associated with a loss of cone survival (**Figure 5B**), we performed immunofluorescence with an antibody against CAR. Strikingly, in the RARa-VP16/Vegfa electroporated patches, where leakage frequently overlapped with the remaining cones, the CAR+ cones were sparser compared to the RARa-VP16 control patches where leakage was rarely present (**Figure 5C**). When we quantified CAR+ cones within electroporated patches, we found that RARa-VP16 alone significantly increased the number of surrounding cones, as expected, but concomitant overexpression of Vegfa led to a significant decrease in the number of surrounding cones compared to RARa-VP16 alone, although they were not completely reduced to the level of RARa-VP16^-^ patches (Mean cones/BFP+ area [cones/10,000 *µ*m^2^] ± SD: No Cre/No RARa-VP16: 12.81 ± 4.70; CAG-Cre/No RARa-VP16: 13.09 ±5.20; No Cre/CAG-RARa-VP16: 32.97 ± 5.35; CAG-Cre/CAG-RARa-VP16: 23.73±6.30) (**Figure 5D**). These findings demonstrate that ectopic Vegfa expression is sufficient to both induce leakage downstream of RA activation and reduce RA-mediated cone survival in rd1, suggesting that ectopic RA signaling protects nearby cones, at least in part, by preventing nearby leakage.

**Figure 5:**
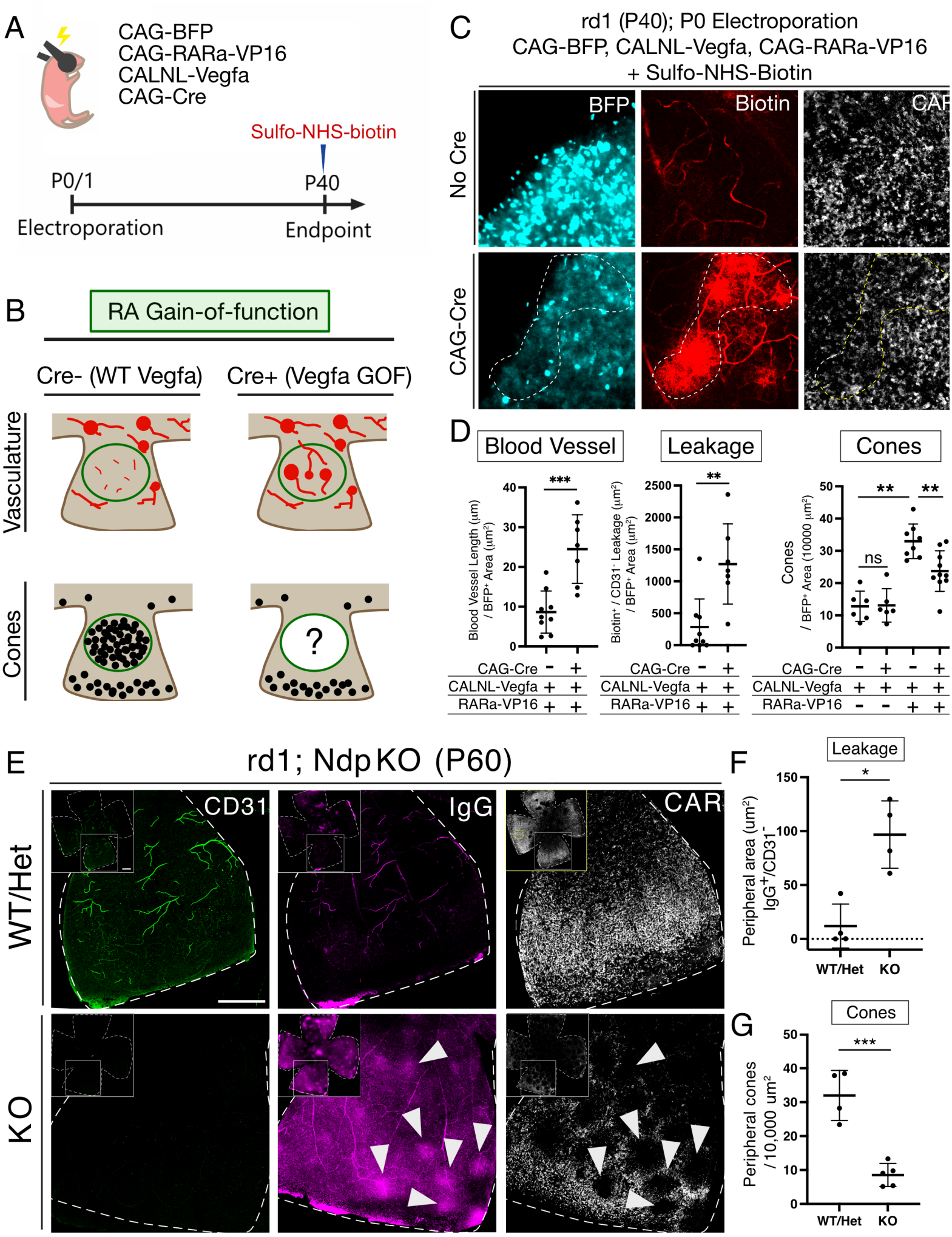
Genetic induction of vascular leakage attenuates the cone-protective effects of both ectopic and endogenous RA signaling. (**A**) Experimental setup to ectopically activate RA signaling and ectopically express Vegfa via in vivo electroporation. Neonatal rd1 pups were subretinally injected and electroporated with CAG-BFP, CAG-RARa-VP16, CALNL-Vegfa, with or without CAG-Cre, intravenously injected with the Sulfo-NHS-Biotin blood tracer at P40 and euthanized for flatmount analysis. (**B**) Schematic showing our hypothesis that ectopic expression of Vegfa will override the vessel pruning and leakage reduction induced by RARa-VP16 and prevent nearby cone survival. (**C**) Zoomed insets of electroporated patches from rd1 mice at P40 that were intravenously injected with Sulfo-NHS-Biotin and were electroporated with CAG-BFP, CAG-RARa-VP16, and CALNL-Vegfa either without CAG-Cre (top row) or with CAG-Cre (bottom row) in retinal flatmounts. BFP marks the electroporated region (left), fluorophore-conjugated streptavidin marks the Sulfo-NHS-Biotin blood tracer (middle), and immunofluorescence with an antibody against CAR marks surviving cones (right). (**D**) Quantification of deep vascular plexus vessel density within central electroporated patches (Blood Vessel Length [*µ*m] per BFP^+^ Area [*µ*m^2^]) in P40 rd1 mice (No Cre: n = 9, CAG-Cre: n = 7, Student’s two-tailed t-test, p = 0.0005) (left). Quantification of extravascular Sulfo-NHS-Biotin within central electroporated patches (Area [*µ*m^2^] of Biotin^+^/CD31^-^ per BFP^+^ area [10,000 *µ*m^2^]) in P40 rd1 mice (BFP: n = 9, RARa-VP16: n = 7, Student’s two-tailed t-test, p = 0.0024) (middle). Quantification of central CAR^+^ cones (cones per BFP^+^ Area [10,000 *µ*m^2^]) in P40 rd1 mice (No Cre and No RARa-VP16: n = 6, CAG-Cre and No RARa-VP16: n = 6, No Cre + RARa-VP16: n = 8, CAG-Cre + RARa-VP16: n = 10, One-way ANOVA, F(3,26) = 21.33, p *<* 0.0001; Multiple comparisons test, No Cre (no RARa-VP16) vs. CAG-Cre (no RARa-VP16): p = 1.0, No Cre (no RARa-VP16) vs. No Cre (with RARa-VP16): p *<* 0.0001, No Cre (with RARa-VP16 vs. CAG-Cre (with RARa-VP16): p = 0.0085.) (right). (**E**) Retinal flatmounts from P60 rd1 mice with either heterozygous Ndp (top row) or homozygous Ndp knockout (bottom row). Immunofluorescence with antibodies against CD31 (left), IgG (middle), and CAR (right). Insets are whole retinal flatmounts, and larger images are zoomed in regions from the peripheral region of the corresponding retina. White arrowheads indicate areas of IgG leakage that overlap with areas devoid of CAR^+^ cones. (**F**) Quantification of extravascular IgG in the peripheral retina (area [*µ*m^2^] of IgG^+^/CD31^-^) in P60 rd1 mice (Ndp^+/-^ heterozygotes: n = 4, Homozygous Ndp^KO^: n = 4, Mann-Whitney test, p = 0.029). (**G**) Quantification of peripheral CAR^+^ cones (cones per 10,000 *µ*m^2^) in P60 rd1 mice (Ndp^-/+^ heterozygotes: n = 4, Homozygous Ndp^KO^: n = 5, Student’s two-tailed T test, p = 0.0004). Scale bars; 500 *µ*m (E). Statistical significance notation: *p *<* 0.05, **p *<* 0.01, ***p *<* 0.001.

Given that ectopic RA signaling promotes nearby cone survival by reducing nearby leakage, we next sought to determine whether endogenous RA signaling similarly protects cones via its reduction of nearby leakage. As Vegf overexpression could lead to pleiotropic effects beyond inducing angiogenesis and leakage, we aimed to induce vascular leakage via an orthogonal method. To this end, we targeted the non-canonical Wnt ligand Norrin (encoded by *Ndp*), which is necessary for the development of the retinal vasculature and for the establishment and maintenance of the BRB^80–82^. We established a mouse line with X-linked NdpKO (either homozygous *Ndp*^*−/−*^ females or hemizygous *Ndp*^*−/Y*^ males) with the rd1 mutation and analyzed leakage and cone survival in the peripheral retina where endogenous RA signaling is active. Since *Ndp*^*KO*^ mice exhibit aberrant leakage despite a loss of retinal vasculature, we hypothesized that this mutation would lead to leakage in the peripheral retina where endogenous RA signaling causes a loss of nearby vessels and protects nearby cones in rd1. To determine whether *Ndp*^*KO*^ induced leakage in the peripheral retina, we performed flatmount immunofluorescence with antibodies against CD31 and the endogenous blood protein IgG at P60 (**Figure 5E**). In *Ndp*^+*/−*^;rd1 control mice, we observed CD31^+^ deep vascular plexus vessels and frequent extravascular IgG in the central retina, but very rarely in the periphery. The vasculature and IgG leakage distribution were consistent with our characterization of the vasculature and Sulfo-NHS-Biotin leakage in rd1 mice, indicating that loss of a single copy of *Ndp* does not affect vascular development or BRB integrity. However, in line with the known role of Norrin in retinal vascular development^80,81^, there was a dramatic loss of CD31^+^ deep vascular plexus vessels in *Ndp*^*KO*^ retinas (**Figure 5E**). Importantly, despite the loss of deep vascular plexus vessels in *Ndp*^*KO*^ retinas, we observed widespread leakage of IgG and a significant increase in peripheral retina leakage compared to the heterozygous control (Mean area extravascular IgG [*µ*m^2^ x 10,000] *±* SD: - Heterozygotes: 11.92 *±* 20.36; Homozygous *Ndp*^*KO*^: 96.78 *±* 31.23) (**Figure 5F**). This suggests that *Ndp*^*KO*^ leads to an accumulation of leakage in the peripheral retina, where leakage is normally absent in rd1 at this time point (**Supplementary Figure S2**). To determine whether the increased leakage abolishes the RA-dependent peripheral enrichment of surviving cones, we performed flatmount immunofluorescence with an antibody against CAR. Critically, while heterozygous control mice displayed the expected enrichment of peripheral CAR^+^ cones, there was a significant decrease in the number of peripheral CAR^+^ cones in *Ndp*^*KO*^ (Mean cones/area [cones/10,000 *µ*m^2^] *±* SD: Heterozygotes: 31.98 *±* 7.38; Homozygous *Ndp*^*KO*^: 8.54 *±* 3.40) (**Figure 5, E and G**).

Together, these results demonstrate that a loss of Norrin induces peripheral leakage and abolishes RA-mediated peripheral cone survival, consistent with the model that RA-mediated cone survival is dependent upon reduction in vascular leakage.

Taken together, two independent genetic approaches that promote vascular leakage impaired both endogenous and ectopic RA-dependent cone survival. This suggests that the cone-protective effect of RA signaling is dependent, at least in part, on a reduction of nearby leakage. These genetic manipulations of vascular leakage complement our pharmacological manipulations using Aflibercept, further demonstrating that vascular leakage is a critical mediator of secondary cone degeneration in the rd1 mouse model of RP.

### Ectopic induction of leakage is not sufficient to cause cone death if rods are present

Our findings indicate that vascular leakage impinges upon cones and contributes causally to their degeneration in the rd1 mouse model of RP. We next asked whether leakage is sufficient to induce cone death in wildtype mice in which rods are still present, or if rods must be lost to sensitize cones to the detrimental effects of leakage (**figure 6A**). To test this, we ectopically expressed Vegfa in wildtype (CD-1) mice using *in vivo* electroporation. P0 or P1 pups were subretinally injected with CAG-BFP and the Cre-dependent CALNL-Vegfa, either with (Vegfa gain-of-function) or without (control) CAG-Cre (**figure 6B**). We euthanized mice at P27, a time point at which cones rapidly degenerate in rd1 mice. To visualize leakage, we intravenously injected the Sulfo-NHS-Biotin blood tracer prior to euthanasia, and we analyzed cones by performing immunofluorescence with an antibody against CAR in retinal flatmounts (**Figure 6C**). As expected for wildtype mice, we did not observe extravascular Sulfo-NHS-Biotin in the Cre^-^ control electroporation. Strikingly, in the Cre-positive Vegfa gain-of-function electroporation, we observed abundant extravascular Sulfo-NHS-Biotin, occupying almost the entire electroporated area, and far exceeding the severity of leakage we typically observe in rd1 mice at any time point. Nevertheless, CAR^+^ cones appeared equally abundant in control and Vegfa gain-of-function electroporated patches (**figure 6C**). This indicates that leakage is not sufficient to cause cone death in a wild-type background without primary rod degeneration. This finding supports a model in which primary rod degeneration in rd1 both leads to vascular leakage and sensitizes cones to the detrimental effects of the resulting leakage.

**Figure 6:**
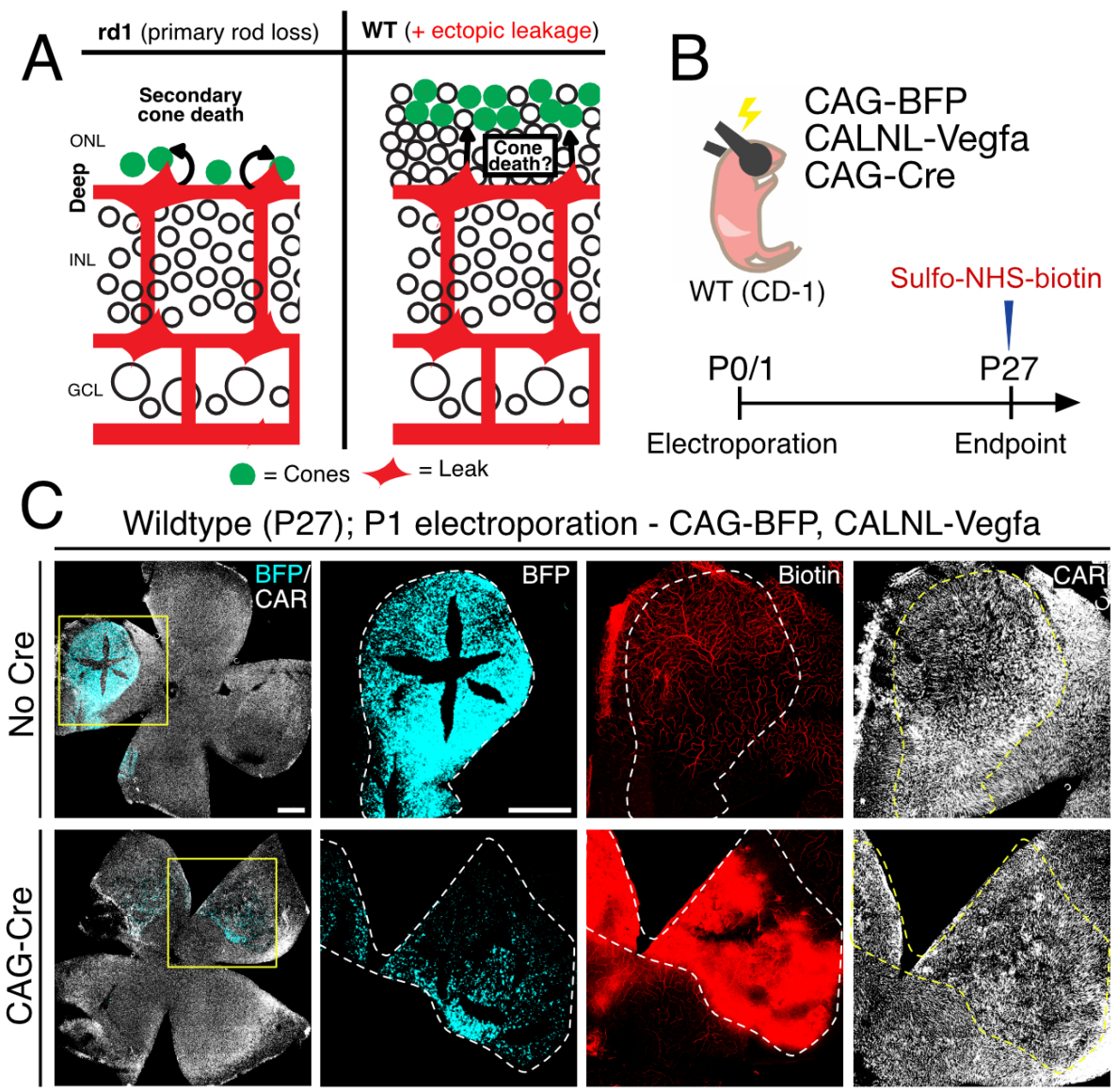
Genetic induction of leakage in a wild-type background does not induce cone degeneration. (**A**) Schematic showing the outstanding question of whether the ectopic induction of leakage is sufficient to induce cone degeneration in a wildtype background in which rods are present in the ONL (right). (**B**) Experimental setup to genetically induce vascular leakage in WT mice. Neonatal WT pups were electroporated with CAG-BFP and CALNL-Vegfa, with (Vegfa gain-of-function) or without (control) CAG-Cre. At P27, electroporated mice were intravenously injected with the Sulfo-NHS-Biotin tracer and euthanized for flatmount analysis. (**C**) Representative images of retinal flatmount immunofluorescence with an antibody against CAR and with fluorophore-conjugated streptavidin from P27 WT mice that were electroporated at P1 and received intravenous injections of Sulfo-NHS-Biotin prior to euthanasia. Whole retinas with CAR immunofluorescence and BFP (left) with magnified insets of BFP^+^ electroporated patches with individual channels (right three panels). Scale bars; 500 *µ*m (C).

## DISCUSSION

Previous studies have identified vascular remodeling and blood-retinal barrier (BRB) dysfunction as common features of Retinitis Pigmentosa (RP)^51–59^, although whether vascular leakage causally contributes to secondary cone degeneration has remained unclear. Here, we demonstrate that vascular leakage is temporally and spatially associated with secondary cone degeneration and, importantly, that reducing leakage preserves cones in the rd1 mouse model of RP. Pharmacological inhibition of VEGF signaling with Aflibercept significantly reduced vascular leakage and increased cone survival, supporting a causal contribution of vascular leakage to secondary cone degeneration. Furthermore, using an orthogonal genetic approach, we demonstrate that the cone-protective effect of Retinoic Acid (RA) signaling is dependent, at least in part, on its ability to reduce nearby leakage. Together, these complementary pharmacological and genetic approaches establish vascular leakage as a causal contributor to secondary cone degeneration and identify the retinal vasculature as a potential therapeutic target for preserving cones in RP.

Our conclusion that vascular leakage contributes causally to secondary cone degeneration is supported by two complementary experimental approaches. First, pharmacological inhibition of VEGF signaling with Aflibercept significantly reduced leakage and preserved cones in rd1. However, because VEGF signaling regulates multiple aspects of vascular biology^83,84^ and may also affect other cell types of the retina beyond the vasculature^85^, these experiments alone cannot rule out the possibility that the cone-preserving and leakage-reducing effects of Aflibercept are independent of one another. We therefore used VEGF-independent genetic manipulations of RA signaling as a molecular toggle to modulate cone survival/degeneration and determine whether the cone survival effect of RA signaling was mediated by interactions with the retinal vasculature. Ablation of endogenous RA signaling increased vascular density and leakage in the dorsal retina and caused a loss of dorsal cones, which are usually resilient to degeneration. Conversely, ectopic activation of RA signaling, which promotes central cone survival, also promoted vascular pruning and reduced leakage in the central retina. Importantly, genetically inducing leakage through two orthogonal methods, either Vegfa overexpression or Norrin knockout, attenuated RA-mediated cone survival, indicating that both endogenous and exogenous RA signaling promote cone survival by reducing vascular leakage. Although we cannot exclude the possibility that VEGF inhibition and RA signaling promote cone survival through additional mechanisms unrelated to the vasculature, the convergence of these pharmacological and genetic approaches in influencing cone survival, at least in part, through an effect on vascular leakage, supports a causal role of leakage in secondary cone degeneration in RP. An important next step to validate our VEGF inhibition experiments will be to genetically induce leakage with concomitant Aflibercept treatment and determine whether this abolishes the cone survival effect.

It is currently unclear whether vascular leakage is the primary driver of cone degeneration in RP, or one of multiple contributing factors. An important question raised by these findings is how leakage interacts with other mechanisms previously implicated in secondary cone degeneration. Oxidative stress, metabolic insufficiency, and neuroinflammation have all been proposed to contribute to cone loss following rod degeneration^11–19,22,23,27,28^. These mechanisms are not necessarily independent of vascular dysfunction and may instead represent interconnected components of a broader pathological process. For example, oxidative stress can compromise blood-CNS barrier integrity^86,87^, potentially promoting vascular leakage, while leakage of blood-derived molecules such as fibrinogen, hemoglobin, and free Iron can also induce oxidative stress^88–90^. Similarly, extravasation of blood-derived proteins and inflammatory mediators could activate immune cells and promote local inflammatory responses^91,92^. Increased vessel permeability may also facilitate the infiltration of peripheral immune cells, such as inflammatory monocytes, into the retina, which could contribute to cone death^93–95^. An interesting possibility is that these processes establish a positive feedback loop in which oxidative stress and inflammation promote vascular dysfunction, which in turn further exacerbates oxidative and inflammatory stress. Determining how vascular leakage interacts with these previously established mechanisms will be important for understanding the complex pathophysiology of secondary cone degeneration.

Our findings have potential therapeutic implications for RP. Given the genetic heterogeneity of the disease, targeting a shared mechanism of cone degeneration represents an attractive gene-agnostic therapeutic strategy. Vascular leakage has been documented in patients with RP, even in the absence of cystoid macular edema^53,57,58^, suggesting that BRB dysfunction may be relevant to human disease. Our findings raise the possibility that preventing or reducing vascular leakage could preserve cones and thereby slow the progression of vision loss. Notably, anti-VEGF therapies, including Aflibercept, are already widely used to treat retinal diseases associated with vascular leakage, including neovascular age-related macular degeneration and macular edema^71,72^. Previous clinical studies have investigated anti-VEGF treatment in patients with RP-associated macular edema and demonstrated reductions in edema, although significant improvements in visual function have not consistently been observed over short treatment periods^96,97^. However, the therapeutic rationale proposed here does not suggest a potential for restoration of vision loss by VEGF inhibition, but rather a preservation of existing vision over the course of years. Furthermore, our observation that Aflibercept preserves cones even when administered after the onset of leakage and cone degeneration in rd1 suggests that vascular stabilization may remain beneficial after disease progression has begun.

There are several limitations of our study that should be considered. First, although we demonstrated increased cone survival following pharmacological reduction of vascular leakage with Aflibercept treatment, we were unable to determine whether this translates into improved visual function. The rapid disease progression of rd1 mice and the severe degeneration that occurs early in postnatal development, prior to the administration of Aflibercept, complicate the interpretation of functional and behavioral measurements. Future studies incorporating electroretinography and optomotor responses will be important to determine whether the surviving cones are functional. Second, although we demonstrated that leakage contributes causally to cone degeneration in rd1, we cannot determine whether this causal relationship is a gene-agnostic feature of RP or specific to the rd1 model, as we did not recapitulate the cone-preserving effects of Aflibercept in genetically distinct RP models. We were unable to extend these experiments to other RP models, like Rho^-/-^, because they do not degenerate as rapidly as rd1. We demonstrated that the duration of Aflibercept-mediated leakage reduction was relatively short following a single intravitreal injection, limiting the extent of long-term cone preservation that could be achieved with this approach. Furthermore, repeated intravitreal injections did not provide additional cone protection, potentially because of damage associated with the injection procedure itself. Developing approaches that enable sustained BRB restoration, potentially through AAV-mediated expression of factors that promote BRB integrity (e.g., genetically encoded Aflibercept), will be important for evaluating long-term cone preservation and extending these studies to slower-degenerating RP models that better enable functional vision assessment.

In summary, our findings establish vascular leakage as a causal contributor to secondary cone degeneration in a mouse model of RP. While future studies are needed to determine the gene-agnostic applicability and translatability of these findings, they suggest a therapeutic potential for targeting BRB dysfunction to slow vision loss in patients with RP.

## MATERIALS AND METHODS

### Animals

All animals were handled in accordance with protocols approved by the Institutional Animal Care and Use Committee (IACUC) of Massachusetts Eye and Ear (IACUC protocol #2023N000037). All studies conform to federal and local regulatory standards. Mice were housed on ventilated racks on a standard 12 h light-dark cycle. FVB/rd1 mice (cat. #207) and CD-1 mice (cat. #22) were purchased from Charles River Laboratories. RARE-LacZ mice (stock #008477) and Pdgfra-Cre mice (stock #013148) were purchased from Jackson Laboratory. *Rho*^-/-^ mice were backcrossed to a C57BL/6 background and generously shared by Connie Cepko at Harvard Medical School, Boston, MA. *Aldh1a1*^Fl/Fl^ mice were generously shared by Norbert Ghyselinck at IGBMC, France, and *Ndp*^-/-^ mice were generously shared by Jeremy Nathans at Johns Hopkins Medical School, Baltimore, MD.

For experiments in retinal degeneration mouse lines, cages were housed on the same rack to control for light exposure. For experiments that involved comparison of conditions, both conditions were included among littermates, and both sexes were roughly equally represented between conditions. For tissue harvest, mice were euthanized with CO_2_ followed by cervical dislocation.

### Plasmids

CAG-RAR*α*-VP16 (#185559) and CAG-Cre (#125574) were purchased from Addgene. CALNL-Vegfa was newly generated for this study and will be deposited on Addgene.

### Retina Flatmount IHC

Eyes were enucleated, and retinas were dissected in PBS with the lens intact. Retinas were then fixed in 4% paraformaldehyde (Pierce 16% Formaldehyde w/v, Methanol-free, Life Technologies Corporation cat. #28906, diluted in PBS) for 20 minutes at room temperature (RT), followed by two 5-minute washes in PBS. Samples were subsequently incubated in blocking buffer containing 4% donkey serum (Jackson ImmunoResearch, cat. #017-000-121), 0.3% Triton X-100 (MilliporeSigma, cat. #X100-500mL), and 0.3% bovine serum albumin (BSA; Jackson ImmunoResearch, cat. #001-000-162) diluted in PBS for 15 minutes at RT. Retinas were incubated with primary antibodies diluted in blocking buffer for 2–4 hours at RT. Primary antibodies included rabbit anti-Cone Arrestin (1:1000, Millipore Sigma, cat. #AB15282), chicken anti-*β*-galactosidase (1:3000, Aves Labs, cat. #BGL1010), goat anti-*β*-galactosidase (1:3000, AbD Serotec, cat. #4600-1409), rat anti-CD31 (1:1000, BD Pharmingen cat. #550274), and rabbit anti-Collagen IV (1:100, BioRad cat. #2150-1470). For detection of endogenous mouse IgG, Alexa Fluor 647-conjugated anti-mouse IgG secondary antibody (1:750, Jackson ImmunoResearch, cat. #715-605-151) was added during primary antibody incubation. To visualize the Sulfo-NHS-Biotin blood tracer (Thermo Fisher Scientific, cat. #S21381), Alexa Fluor 555-conjugated streptavidin (1:750, Thermo Fisher Scientific, cat. #S21381) was also added during primary antibody incubation. All incubations involving fluorescently conjugated reagents were performed in the dark. Following primary antibody incubation, retinas were washed three times with PBS for 5 minutes and incubated with the appropriate Alexa Fluor 488-, 594-, or 647-conjugated secondary antibodies (1:750, Jackson ImmunoResearch) diluted in blocking buffer for 45 minutes at RT in the dark. Samples were subsequently washed three times for 5 minutes with PBS, and the lenses were removed. Retinas were flatmounted onto No. 1.5 coverslips (VWR, cat. #48393-241), flattened with a paintbrush, and allowed to dry. Coverslips were then mounted onto Superfrost Plus microscope slides (VWR, cat. #48311-703) using Fluoromount-G (SouthernBiotech, cat. #0100-01).

### Retina Cryosection

Eyes were enucleated, and retinas were dissected in PBS with the lens intact. Retinas were fixed in 4% PFA for 20 min at RT with gentle agitation. For SABER-FISH experiments, freshly opened PFA ampules were used for fixation. Following fixation, retinas were washed twice for 5 minutes in PBS, and the lenses were removed. Fixed retinas were incubated in 30% sucrose in PBS (EMD Millipore Sigma, cat. #S0389-5KG) at RT with gentle agitation for approximately 30 min, or until the tissue sank to the bottom of the solution. Retinas were then transferred into Tissue-Tek cryomolds (Sakura, cat. #25608-922) and embedded in a 50% OCT/15% sucrose solution, prepared by mixing equal volumes of 100% Tissue-Tek OCT compound (Sakura, cat. #25608-930) and 30% sucrose in PBS. Samples were snap-frozen in a dry ice/ethanol slurry and stored at *−*80 ^*°*^C until sectioning. Retinas were cryosectioned at 30 *µ*m using a cryostat maintained at *−*20 ^*°*^C. Sections were collected onto positively charged Superfrost Plus microscope slides and stored at *−*80 ^*°*^C until further processing.

### Retina section Immunohistochemistry

Cryosectioned retina slides were removed from *−*80 ^*°*^C storage and washed twice with approximately 3 mL of PBS for 1 minute per wash to remove residual OCT. Slides were then dried completely to facilitate tissue adherence, followed by rehydration with approximately 3 mL of PBS. After removing the PBS, sections were incubated with 500 *µ*L of blocking buffer for at least 15 minutes at RT. The blocking buffer was removed, and sections were incubated with 500 *µ*L of primary antibodies diluted in blocking buffer for 2 hours at RT. Following primary antibody incubation, slides were washed three times for 5 minutes with PBS and incubated with 500 *µ*L of the appropriate secondary antibodies diluted in blocking buffer (1:750) for 1 hour at RT. For experiments with Sulfo-NHS-Biotin, Streptavidin-555 was added with secondary antibodies. Slides were subsequently washed three times with PBS for 5 minutes per wash and dried completely. Finally, Fluoromount-G was added to sections, and a No. 1.5 coverslip was placed over each section. Slides were allowed to dry overnight at RT.

### Single Molecule FISH

SABER-FISH was performed for RNA FISH on retinal cryosections as previously described (Kishi et al., 2019). In brief, cryosectioned slides were removed from *−*80 ^*°*^C storage and washed twice with approximately 3 mL PBS for 1 minute per wash to remove residual OCT. Sections were then dried completely to facilitate tissue adherence. A SecureSeal Hybridization Chamber (Grace Bio-Labs, cat. #621502) was applied around the tissue sections. Samples were rehydrated with 100 *µ*L PBS for 1 minute, followed by incubation with 100 *µ*L of pre-warmed (43 ^*°*^C) 40% wHyb solution (2*×* SSC (Thermo Fisher Scientific, cat. #15557044), 40% deionized formamide (MilliporeSigma, cat. #S4117), 1% Tween-20 (Sigma-Aldrich, cat. #P2287) diluted in UltraPure Water (Thermo Fisher Scientific, cat. #10977023)) for 30 min at 43 ^*°*^C. The 40% wHyb solution was removed, and 100 *µ*L of pre-warmed Probe Mix was added to each chamber. Probe Mix was prepared using 1 *µ*g of probe per gene in 96 *µ*L Hyb1 solution (2*×* SSC, 50% deionized formamide, 12.5% Dextran Sulfate (MilliporeSigma cat. #D8906), 1.25% Tween-20), diluted up to 120 *µ*L with UltraPure Water. Samples were incubated at 43 ^*°*^C overnight for at least 16 hours. The following day, slides were washed twice with pre-warmed 40% wHyb for 30 min per wash at 43 ^*°*^C, followed by two washes with pre-warmed 2*×* SSC for 5 min per wash at 43 ^*°*^C. Samples were subsequently incubated with 100 *µ*L of Fluorescent Oligonucleotide Mix, consisting of 100 *µ*L PBS and 2 *µ*L of each 10 *µ*M fluorescent oligonucleotide, for 10 min at 37 ^*°*^C. Following fluorescent oligonucleotide hybridization, sections were washed three times with PBS for 5 minutes per wash at RT. DAPI (Thermo Fisher Scientific, cat. #D1306; 1:50,000 of 5 mg/mL stock solution in PBS) was added for 5 min, followed by one additional PBS wash. Slides were dried completely and mounted using Fluoromount-G (without DAPI) and No. 1.5 coverslips (24 *×* 50 mm). Slides were imaged by confocal microscopy within hours of mounting.

For performing SABER-FISH with retina flatmounts, the same protocol was used but with slight modifications: flatmounts were kept in 24-well plates, buffer/probe/oligo solution volumes were increased to sufficiently fill wells, 40% wHyb incubation steps were increased to 90 minutes, 2*×* SSC incubation steps were increased to 30 minutes, and probe mix incubation was increased to 48–72 hours. The oligo sequences for the probes *Vegfa* are available in supplementary files.

### In vivo electroporation

Subretinal injection and in vivo electroporation were performed in neonatal (P0–P1) mice. Glass injection needles were prepared by pulling capillaries (Fisher Scientific, cat. #NC9630490) using a needle puller (Kopf, model #730), followed by beveling on two edges using a microgrinder (Narishige, model #EG-402). Plasmid DNA preparations (10 *µ*g of each plasmid in 10 *µ*L UltraPure Water) were combined with 0.5 *µ*L of 2.5% FastGreen (Sigma-Aldrich, cat. #F7252-5G) to facilitate visualization of the injection. Neonatal mouse pups were anesthetized by cryoanesthesia on ice. A small incision was made along the eyelid crease using a 30-gauge needle, and the eye was gently exposed using blunt forceps. The beveled glass injection needle was inserted through the sclera, through the neural retina, and into the subretinal space. The DNA solution was delivered using a FemtoJet pressure injector (Eppendorf, model: Femtojet 4i) with the following settings: 330 Pa for 3 s. Following injection, the needle was withdrawn, and the eye was repositioned into the socket using a PBS-moistened cotton applicator before closing the eyelids. For electroporation, PBS-moistened electrodes (BTX, supplier #450119) were positioned with the positive electrode above the injected eye and the negative electrode beneath the head. Electroporation was performed using an electroporator (BTX, model ECM-83) with the following parameters: 80 V, 50 ms pulse-on, 950 ms pulse-off, and five pulses. Following electroporation, the eye and surrounding area were gently dried with a cotton applicator to ensure complete eyelid closure.

### Anti-VEGF administration

Either anti-VEGF treatments or PBS was administered via intravitreal injection. Prior to injections, mice were anesthetized with intraperitoneal injections of a ketamine/xylazine cocktail (10 mg/mL ketamine and 1 mg/mL xylazine) at a volume of 0.10 mL/11 g bodyweight. For adult intravitreal injections, the eye was gently proptosed, and a small entry site was created through the sclera using a 31-gauge needle. Following removal of the needle, excess vitreous humor was gently removed from the entry site using a sterile Kimwipe. The eye was subsequently proptosed again, and a Hamilton syringe (cat. #7632-01) fitted with a beveled needle was inserted through the scleral entry site into the vitreous cavity, taking care to avoid the lens and retina. Injection material (1.25 *µ*L) was slowly delivered into the vitreous cavity. The needle was gradually withdrawn, and Hypromellose (GenTeal Tears, Alcon) was immediately applied to the eye. Animals were subsequently returned to their cages on a heating pad and monitored during recovery from anesthesia. Injection material included either PBS (Thermo Fisher Scientific, cat. #10010049), Aflibercept (114.3 mg/mL), Bevacizumab (25 mg/mL), or Faricimab-svoa (120 mg/mL) combined with FastGreen to visualize injected material during the procedure.

### Intravenous Blood Tracer Injections

To administer the Sulfo-NHS-Biotin (Thermo Fisher Scientific, cat. #S21381) blood tracer, albino mice (rd1/FB) received tail vein injections. In brief, mice were placed in a tail vein restrainer (Braintree Scientific, TV-150) and the tails were warmed using a paper towel moistened with pre-warmed water (58 ^*°*^C) to facilitate vasodilation. The lateral tail vein was identified, and 200 *µ*L of Sulfo-NHS-Biotin (20 mg/mL in UltraPure water) was administered using a 30-gauge needle inserted bevel up. Mice were returned to their cages and euthanized 20 min after injection.

### Image Acquisition

For imaging CAR immunofluorescence, fluorescent flatmount imaging was performed with a Nikon Eclipse 90i inverted fluorescence microscope using the 10*×* objective. Nikon Elements Acquisition Software (AR 5.02) was used for image acquisition. For imaging immunofluorescence corresponding to the vasculature/leakage (CD31, Sulfo-NHS-Biotin, IgG, Collagen IV), and for SABER-FISH, fluorescent flatmount and section imaging were performed with a Leica SP8 confocal microscope with 488, 561, and 640 laser lines. Fiji and Affinity Photo 2 were used for image processing and analysis. White/black levels were adjusted in Affinity Photo 2 with identical settings for control and experimental images.

### Vascular Leakage Quantification

Vascular leakage was quantified in confocal images of retina flatmounts at the deep vascular plexus layer. Regions positive for either Sulfo-NHS-Biotin (blood tracer) or IgG (endogenous blood protein), but negative for CD31 (vascular endothelial marker), were manually outlined, and the combined area of these regions was measured for each retina in Fiji. For total leakage, all extravascular Sulfo-NHS-Biotin-positive or IgG-positive regions throughout the retina were included. To quantify leakage within electroporated patches, only leakage regions within central BFP-positive patches were included. The central region was defined by a 3000 *µ*m diameter circle centered on the optic nerve head; regions outside this boundary were excluded to minimize peripheral regions with endogenous RA signaling. The total area of the BFP-positive patch within this central region was also measured. Leakage was normalized to the area of the central BFP-positive region and expressed as *µ*m^2^ leakage per 10,000 *µ*m^2^ of central BFP-positive tissue.

To quantify leakage in the dorsal retina, the dorsal side of the eye was cauterized using a cauterizing pen (Bovie Medical, cat. #AA2) and marked with a Sharpie marker prior to enucleation. During dissection, a small incision was made along the ventral edge, with the opposite edge designated as the dorsal edge. A line extending from the dorsal edge toward the optic nerve head, with a length equal to one-third of the retinal diameter, was used to define the dorsal region. A perpendicular line drawn at the endpoint of this line defined the ventral boundary of the dorsal region. Leakage area within this region and the total dorsal retinal area were measured. Leakage was normalized to the dorsal retinal area and expressed as *µ*m^2^ leakage per 10,000 *µ*m^2^ of dorsal retinal area.

### Blood Vessel Length Quantification

Blood vessel length was quantified in confocal images of retinal flatmounts at the deep vascular plexus layer. Blood vessels, identified by CD31 (vascular endothelial marker) immunostaining, were manually traced in Fiji. To quantify vascular density, one 45,456 *µ*m^2^ region of interest (ROI) was drawn within each of the four petals of the retina at a distance corresponding to 25% of the retinal radius from the optic nerve head, with each of the ROIs equally spaced apart to randomly sample four equal-sized regions of the central retina. The combined length of blood vessels within these four ROIs was measured and normalized to their combined area. Vascular density was expressed as blood vessel length (*µ*m) per 10,000 *µ*m^2^. To quantify blood vessel length within electroporated patches, the lengths of blood vessels within BFP-positive regions were measured and normalized to the total area of the corresponding BFP-positive patch. To quantify blood vessel length in the dorsal retina, the dorsal region was delineated as described above for vascular leakage quantification. The combined length of blood vessels within this region was measured and normalized to the total dorsal area. Vascular density in both regions was expressed as blood vessel length (*µ*m) per 10,000 *µ*m^2^.

### Cone Quantification

For central cone quantification, in widefield images at the plane of cone cell bodies, one 105,625 *µ*m^2^ region of interest (ROI) was drawn within each of the four petals of the retina at a distance corresponding to 25% of the retinal radius from the optic nerve head, with each of the ROIs equally spaced apart to randomly sample four equal-sized regions of the central retina. Cones (CAR^+^ cells) were manually counted in Fiji by a blinded investigator for each ROI, and the number of cones per 10,000 *µ*m^2^ was calculated by normalizing to the area of the ROIs. For peripheral cone quantification, 105,625 *µ*m^2^ ROIs were placed at 75% of the radius from the optic nerve head on each of the four petals. For cone quantification within central electroporated patches, a 3000 *µ*m diameter circle was drawn centered at the optic nerve head, and regions outside of the circle were not quantified to exclude peripheral cones and minimize the effect of endogenous RA signaling. BFP-positive regions were cropped at the peripheral border demarcated by the circle. Cones within cropped BFP-positive regions were manually counted in Fiji. All manual cone counting was performed by a blinded investigator.

### Statistical Analysis

Statistical analyses were selected based on the distribution of the data. Normality was assessed using the Shapiro–Wilk test. Normally distributed data were analyzed using two-tailed Student’s *t*-tests, one-way ANOVA followed by Tukey’s post hoc test, or two-way ANOVA, as appropriate. For data that did not meet the assumptions of parametric testing, the Mann–Whitney test was used. GraphPad Prism 11 software was used to perform statistical tests. Experimental groups were represented within the same litters to minimize potential effects of litter-to-litter variability. Male and female mice were included in approximately equal proportions across experimental conditions.

## Acknowledgments

We would first like to thank members of the Amamoto Lab and the Ocular Genomics Institute for their insightful discussions and support throughout this work. We also gratefully acknowledge the Massachusetts Eye and Ear (MEE) animal facilities for their assistance with animal husbandry and care, as well as the MEE Imaging Core Facility for providing access to the Leica SP8 confocal microscope, which was instrumental in the completion of this study.

## Author Contributions

Conceptualization: J.B. and R.A.; Methodology: J.B., S.F., S.M., R.A.; Formal analysis: V.H., R.A.; Writing – original draft: J.B.; Writing – review & editing: J.B., R.A.; Supervision: R.A.; Funding acquisition: J.B., R.A.

