## Supplementary Material for "Vascular Leakage Contributes to Secondary Cone Degeneration in a Mouse Model of Retinitis Pigmentosa"

### Supplementary Materials

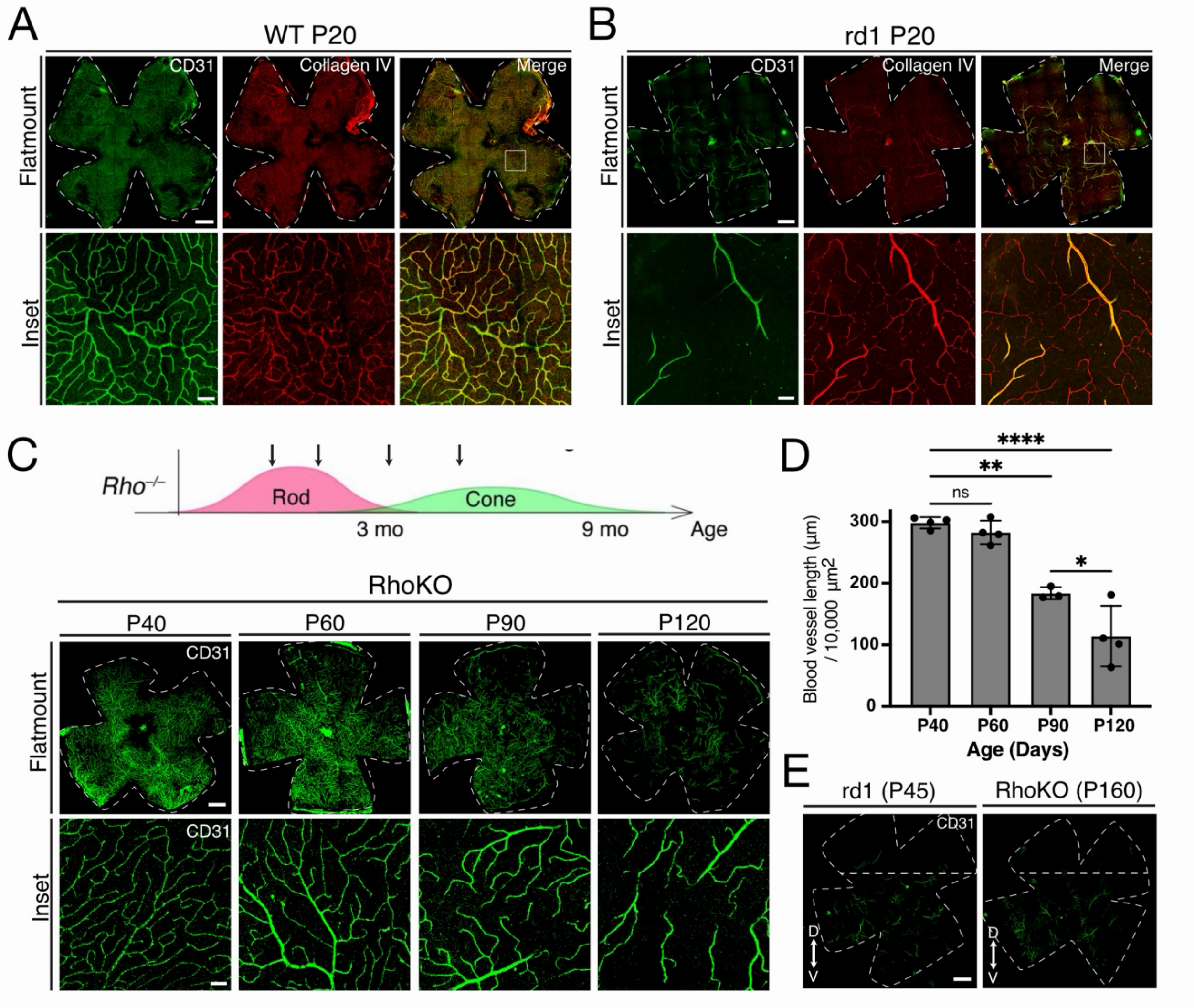


**Supplementary Figure S1. Retinal blood vessels are pruned in mouse models of RP.**

(**A**) Retinal flatmount immunofluorescence with antibodies against CD31 (left) and Collagen IV (middle) from a wildtype (CD-1) and rd1 (**B**) mouse at P20. Whole retinas (top row) and magnified insets (bottom row). (**C**) Schematic of rod and cone death in the $Rho^{-/-}$ mouse model of RP (Top). Black arrows denote the degenerative phase during the endpoints used for vascular analysis. Retinal flatmount immunofluorescence with an antibody against CD31 from $Rho^{-/-}$ mice at P40, P60, P90, and P120, respectively (Bottom). Whole retinas (top row) and magnified insets (bottom row). (**D**) Quantification of $CD31^+$ blood vessel length per 10,000 $\mu m^2$ of retinal area for $Rho^{-/-}$ from P40 – P120 ($n = 3 – 4$ per time point). One-way ANOVA, $F(3,11) = 37.14$, $p < 0.0001$; Multiple comparisons test, P40 vs. P60: $p = 0.8631$, P40 vs. P90: $p = 0.0012$, P40 vs. P120: $p < 0.0001$, P90 vs. P120: $p = 0.0344$. (**E**) Retinal flatmount immunofluorescence with an antibody against CD31 from a P45 rd1 mouse (left) and a P160 $Rho^{-/-}$ mouse (right) with the dorsal/ventral axis marked. Dorsal side is facing up, with the dorsal/central boundary marked by a dotted white line. Scale bars; 500 µm (**A - C**, **E**, whole retinas), 50 µm (**A - C**, magnified insets). Statistical significance notation: $*p < 0.05$, $**p < 0.01$, $****p < 0.0001$.

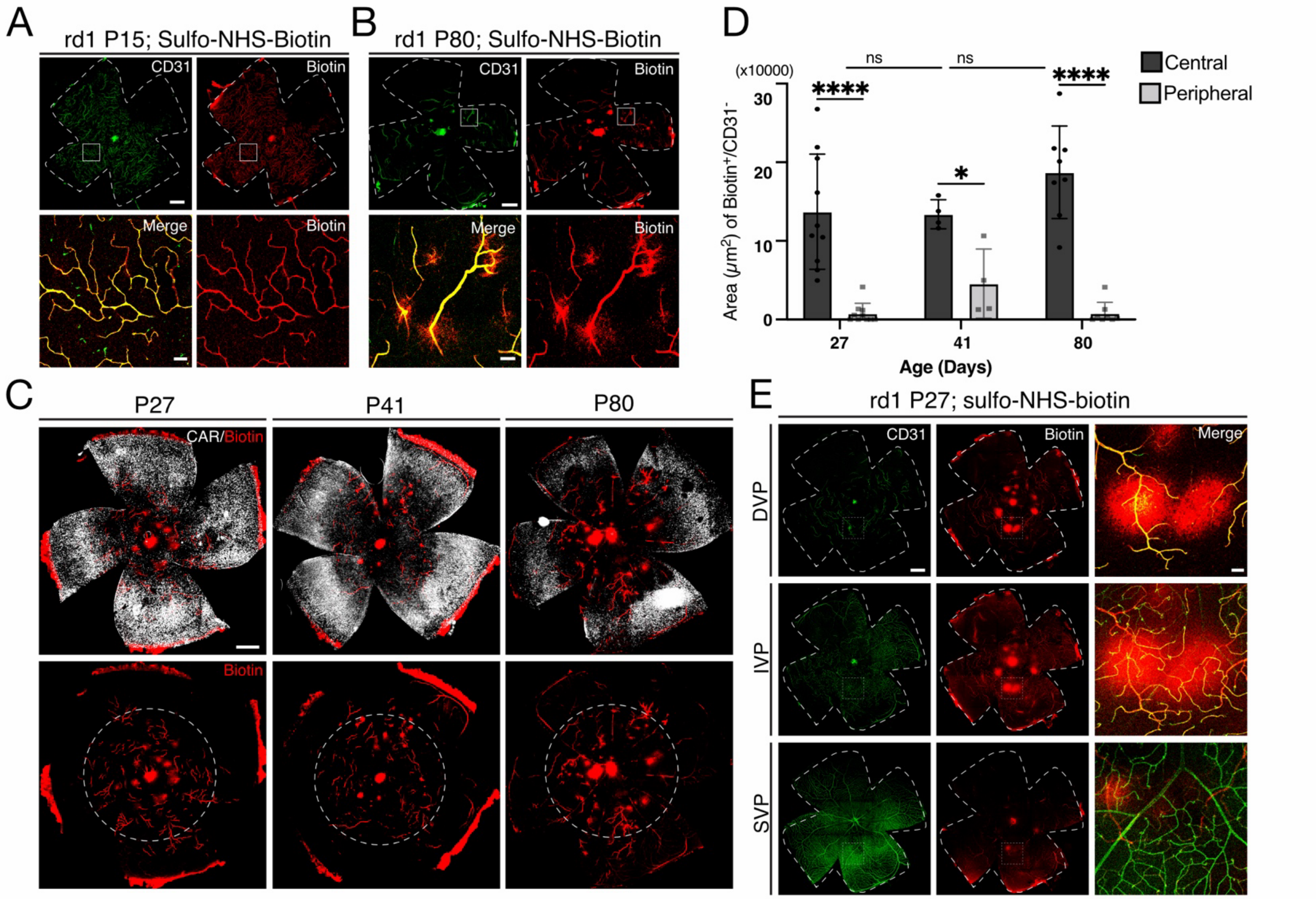



**Supplementary Figure S2. Vascular leakage occurs in the central retina during the course of cone degeneration in the rd1 mouse model of RP.**

(**A**) Retinal flatmount immunofluorescence with an antibody against CD31 (left) and with fluorophore-conjugated streptavidin marking the blood tracer Sulfo-NHS-Biotin (right) in rd1 mice at P15 and (**B**) P80. Whole retinas (top row) and magnified insets (bottom row). (**C**) Representative images of retinal flatmount immunofluorescence with an antibody against CAR and with fluorophore-conjugated streptavidin marking Sulfo-NHS-Biotin from rd1 mice at P27, P41, and P80, respectively. Merged images (top row), Sulfo-NHS-Biotin channel with 3000 μm diameter circles marking the central/peripheral boundaries (bottom row). (**D**) Quantification of vascular leakage (Area [$\mu m^2$] of Biotin+/$CD31^-$) in the central vs. peripheral retina of rd1 mice at P27, P41, and P80 (For each time point and retina region: $n = 4 – 10$). Two-way ANOVA, retinal region: $F(1,38) = 76.51$, $p < 0.0001$; age: $F(2,38) = 1.350$, $p = 0.2714$; retinal region × age interaction: $F(2,38) = 2.809$, $p = 0.0728$. Multiple comparisons test, central vs. peripheral at P27: $p < 0.0001$, P41: $p = 0.0109$, P80: p <

0.0001). (**E**) Confocal images of retinal flatmount immunofluorescence with an antibody against CD31 (left) and with fluorophore-conjugated streptavidin marking Sulfo-NHS-Biotin (middle) from one P27 rd1 retina at the layer of the deep vascular plexus (DVP, top row), intermediate vascular plexus (IVP, middle row), and superficial vascular plexus (SVP, bottom row). Merged magnified inset of one leakage region across three vascular plexuses (right). Scale bars; 500 µm (**A - C**, **E**, whole retinas), 50 µm (**A**, **B**, **E** magnified insets) Statistical notation: $*p < 0.05$, $****p < 0.0001$.

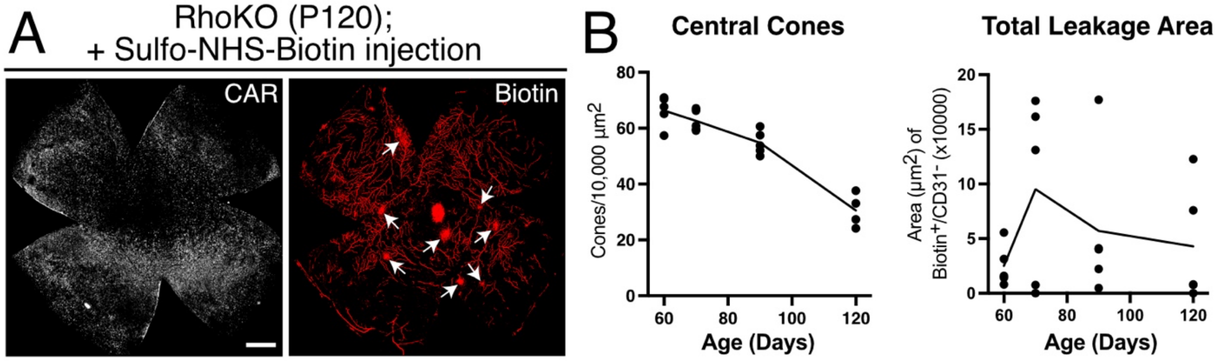


**Supplementary Figure S3. Vascular leakage occurs concurrently with cone degeneration in the genetically distinct $Rho^{-/-}$ mouse model of RP.**

(**A**) Retinal flatmount immunofluorescence with an antibody against CAR (left) and with fluorophore-conjugated streptavidin marking Sulfo-NHS-Biotin (right) in a P120 $Rho^{-/-}$ mouse that was intravenously injected with Sulfo-NHS-Biotin prior to euthanasia. White arrows denote extravascular Sulfo-NHS-Biotin. (**B**) Quantification of cones (cones per 10,000 $\mu m^2$) from four sampled central regions per retina (left) and quantification of extravascular Sulfo-NHS-Biotin (Area [$\mu m^2$] of Biotin+/$CD31^-$) from $Rho^{-/-}$ mice from P60 to P120, n = 4 – 5 per time point. Scale bar; 500 μm (**A**)

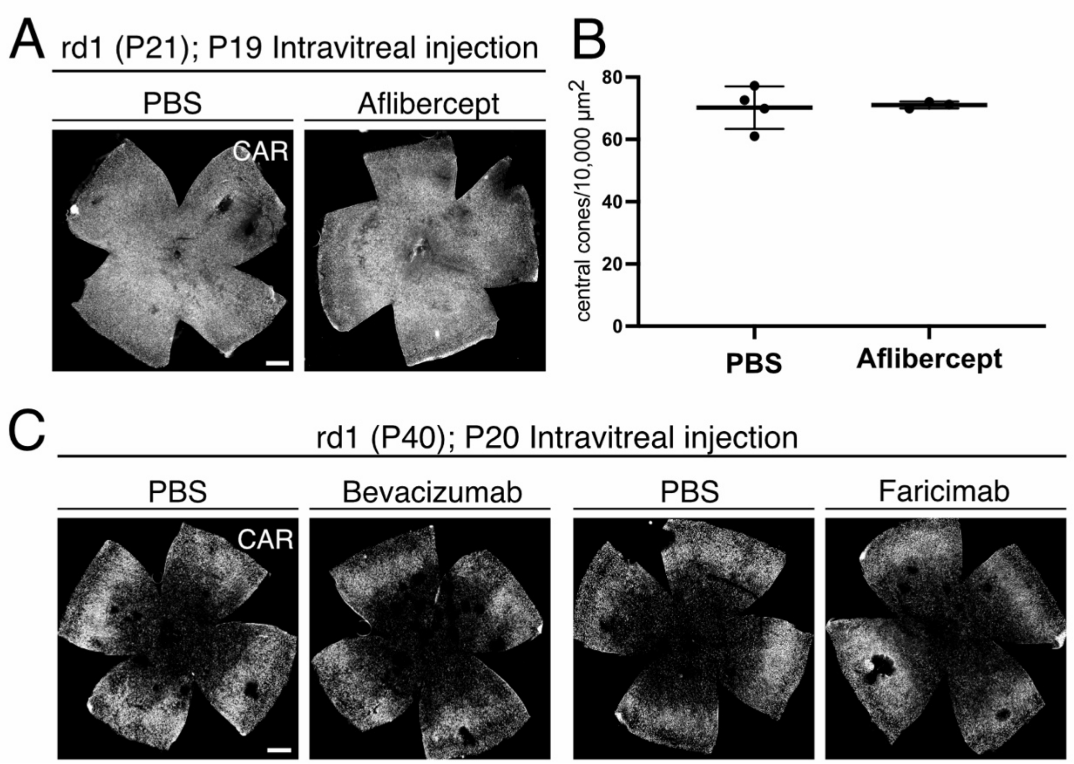


**Supplementary Figure S4. Anti-VEGF treatment does not increase cone number prior to the degenerative phase, and human-specific anti-VEGF does not protect cones during degeneration.**

(**A**) Retinal flatmount immunofluorescence with an antibody against CAR from rd1 mice at P21 that received intravitreal injections of PBS (left) or Aflibercept (right) at P19. (**B**) Quantification of cones (cones per 10,000 µm$^2$) from four sampled central regions from retinas of injected P21 rd1 mice (PBS: n = 5, Aflibercept: n = 3). (**C**) Retinal flatmount immunofluorescence with an antibody against CAR from P40 rd1 mice that received P20 intravitreal injections of PBS or the human-specific anti-VEGF treatments Bevacizumab or Faricimab. Scale bars; 500 µm (**A**, **C**).

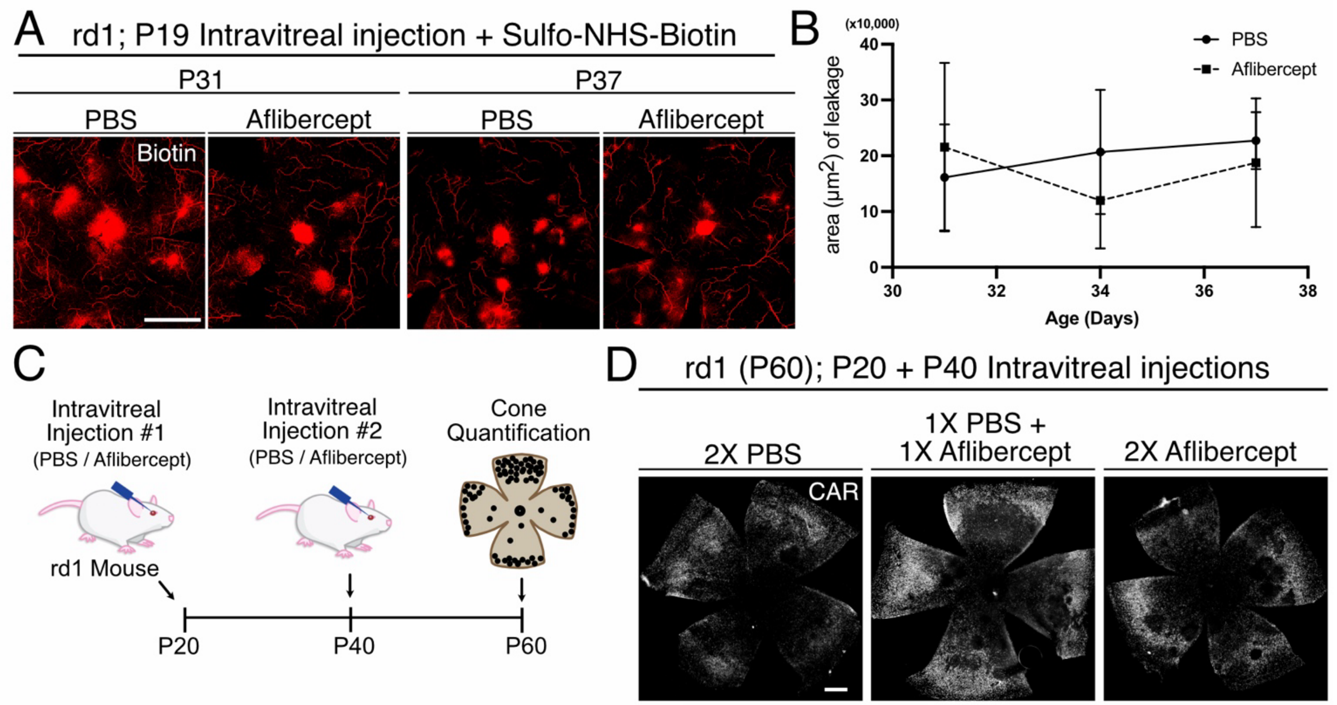



**Supplementary Figure S5. The leakage-reducing effect of Aflibercept wanes between one and two weeks after a single intravitreal injection.**

(**A**) Retinal flatmounts with fluorophore-conjugated streptavidin marking the Sulfo-NHS-Biotin blood tracer from rd1 mice at P31 (left) and P37 (right) that received P19 intravitreal injections of PBS (left images of each respective time point) or Aflibercept (right images of each respective time point). (**B**) Quantification of extravascular Sulfo-NHS-Biotin (Area [$\mu m^2$] of Biotin+/$CD31^-$) in rd1 mice from P31 to P37 that received intravitreal injections of either PBS (solid line and circles) or Aflibercept (dotted line and squares) (n = 4 – 6 for each injection type at each time point. (**C**) Schematic showing the injection strategy for injecting rd1 mice with two doses of Aflibercept and/or PBS. (**D**) Representative images of retinal flatmount immunofluorescence with an antibody against CAR from P60 rd1 mice that received two intravitreal injections (P20 and P40) – either two PBS injections (left), one Aflibercept and one PBS injection (middle), or two Aflibercept injections (right). Scale bars; 500 µm (**A**, **D**).
